# Agentic AI for Historical Data Extraction: A Paradigm Shift in Herbarium Specimen Digitization

**DOI:** 10.64898/2026.12.08.772182

**Authors:** Pierre Tocquin, Laurent Gohy, Nicolas Magain, Denis Baurain

## Abstract

Artificial intelligence is transforming the extraction of structured information from unstructured documents at unprecedented scale. Herbarium labels, diverse in format, language and handwriting, exemplify the challenge of mobilizing historical documents: traditional machine learning approaches have struggled with this variability, requiring extensive domain-specific training and showing limited generalization across institutions. Here we present a zero-shot, layout-agnostic agentic pipeline that couples optical character recognition with large language models to autonomously extract and normalize structured botanical data and metadata from historical herbarium specimens. Comprehensive benchmarking across multiple language models and providers revealed that affordable solutions can achieve performance comparable to premium alternatives. Moreover, robustness across diverse collections was confirmed through external validation on independent datasets. We designed our framework to enable seamless adaptation to large language models’ evolving capabilities and associated tools. The approach is domain-agnostic, making high-quality, large-scale digitization feasible for public institutions, effectively bridging the global biodiversity digitization gap.

## Introduction

Large language models (LLMs) and generative AI are fundamentally transforming information extraction by enabling machines to understand, reason about, and structure unstructured data at unprecedented scales. Trained on billions of tokens through next-token prediction, these models develop emergent abilities such as in-context learning—in its zero-shot form, prompting with a natural-language task description only, without any demonstration example or task-specific training—and complex task solving that are absent in smaller, specialized models^1^. So called frontiers LLMs now achieve human-level performance on professional and academic benchmarks while supporting native multilingual capabilities. This paradigm shift from traditional machine learning—where models require extensive training on domain-specific datasets—to foundation models that can be adapted with minimal examples is revolutionizing how we approach data extraction across scientific domains.

Indeed, wherever historical documents must be mobilized at scale, structured information extraction confronts the same obstacles of degraded print, handwriting, and heterogeneous layouts, while an estimated 84% of natural history museum collections worldwide remain undigitized dark data^2^. To close the gap, agentic orchestration of LLMs with specialized tools is likewise emerging as a domain-general answer to extraction and standardization tasks, from end-to-end information extraction in digitized archival records^3^ to the transcription of entomology collection labels^4^. In this context, herbarium collections exemplify these challenges at an extraordinary scale while representing one of the most valuable sources of biodiversity data in existence.

Herbarium label information extraction has long been a challenging problem that successive advances in computational techniques have attempted to address. The incredible diversity of herbarium labels defeats most traditional approaches. Historically, institutions have relied on manual transcription and on citizen science initiatives in which the general public transcribes specimen labels through online crowdsourcing platforms such as Notes from Nature, DoeDat, DigiVol, and Les Herbonautes^5,6^, but these strategies remain labor-intensive, costly to validate, and prone to errors in the absence of transcription standards. Early deep learning workflows relied on image segmentation to improve OCR accuracy^7^, but object detection models such as YOLOv5 still required annotating at least 2,000 images to train an adequate model and showed variable performance when applied across nine global herbaria^8^. These training demands reflect the persistent obstacles documented in benchmark collections—varying languages, printed and handwritten text formats, and specimen ages—that hinder the constitution of a single universal training set^9^. Model specialization to training contexts necessitates retraining for each new herbarium specimen set, creating a fundamental limitation for large-scale, diverse collections.

Traditionally, herbarium specimens have long served as the foundation of plant taxonomy, systematics, and evolutionary studies^10,11^. They constitute botanical reference libraries where dried plant specimens enable taxonomists to accurately identify species and provide vouchers for research. While these core contributions remain vital, the use of herbarium data has diversified significantly over the last century—across genomics, phenology, biogeography and conservation^10^, now supporting applications addressing contemporary global challenges. Digitized specimens enable the study of plant responses to climate change through phenological research, directly informing climate change adaptation strategies^12^, while herbarium data contributes to food security through agricultural improvement and pathogen studies^13^. Moreover, natural history collections play a critical role in biodiversity conservation and nature recovery^14^. Consequently, herbarium data are increasingly applied across diverse scientific domains including phytogeography, invasion biology, and environmental monitoring, with specimens now used to assess biodiversity patterns and address questions spanning ecology to computer science^15^.

The primary driver enabling this scientific diversification has been large-scale digitization efforts, which dramatically improve accessibility via dedicated herbarium websites and aggregating platforms such as the Global Biodiversity Information Facility (GBIF^16^), iDigBio (https://idigbio.gbif.us), POWO (https://powo.science.kew.org) and ALA^17^. Interoperability across these platforms relies on shared community standards, notably Darwin Core^18^ (DwC), a standardized vocabulary of terms for describing specimen occurrences that lets records from different collections to be merged into a global digital herbarium that enables large-scale ecological analyses^11,12,15,19^. Digitization also removes logistical, financial, and geopolitical barriers to accessing collections. On the global scale, herbarium collections are enormous, with estimates suggesting that more than 400 million specimens are distributed across roughly 4,000 herbaria worldwide^20^. Approximately 33% of herbarium material is currently represented in GBIF, but the proportion of records that include associated images is considerably lower, with vascular plants having the highest share of image-linked records among all groups^21^. Mass digitization initiatives have revealed that while large-scale efforts are feasible, they require rigorous standardization of processes and metadata to ensure data quality and interoperability^18,19,22^. Two principal digitization workflows are generally opposed^23,24^: the linear object-to-image-to-data workflow prioritizes high-throughput imaging but extracts only minimal data from the specimen images, whereas the cascade object-to-data-to-image workflow relies on experts who transcribe and verify labels before final imaging, yielding more complete, higher-quality data but at the cost of a slower, more labor-intensive process. The linear workflow is the most cost-effective per specimen and the only one suited to very large collections, yet it presupposes costly automated imaging equipment (e.g., conveyor belts, high-end scanners) that remains out of reach for many institutions. This trade-off between throughput, cost and data quality therefore limits the extraction of herbarium label data at scale, highlighting the persistent need for improved, automated tools and methodologies that can increase both the rate and quality of digitization without sacrificing accuracy.

The recent emergence of LLMs offers a promising solution to the persistent limitations of traditional machine learning (ML) and deep learning (DL) approaches for information extraction from herbarium labels. Unlike specialized ML/DL models that require extensive training on domain-specific datasets, LLMs bring pre-trained knowledge from massive and diverse text corpora, enabling them to handle the variability inherent in herbarium collections without domain-specific fine-tuning. Building on these capabilities, recent works have demonstrated the feasibility of coupling Optical Character Recognition (OCR) with LLMs to achieve high-quality text label extraction without the need for extensive training on domain-specific datasets^25,26^. However, while these pipelines represent important progress, they do not leverage the full reasoning and complex task-solving capabilities that LLMs can offer. Complementing these LLM-powered approaches, Stenhouse and Thrall^27^ proposed a pipeline that employs OCR services combined with LLM processing to transform raw text into structured metadata outputs. Yet the quality of these pipeline outputs relies exclusively on the instructions given to the LLM via prompt engineering, without explicit validation of data structure or semantic consistency. Because LLMs are prone to generating plausible but nonfactual content^28^, such unconstrained outputs can contain fabricated field names or values, as observed on herbarium labels where more than a quarter of processed specimens contained hallucinated terms and, unlike rule-based extraction, repeated runs are not guaranteed to yield identical results^27,29^. Moreover, the absence of evaluation against a reference dataset renders prompt engineering a trial-and-error process, compromising both the reproducibility and the reliability of the extracted metadata.

To address these persistent challenges, our work aims to develop a zero-shot, layout-agnostic pipeline that couples OCR with LLMs to convert the unstructured content of historical herbarium sheets into structured, normalized and database-ready data. Avoiding the learning of label topology or layout structure is a deliberate objective to keep the pipeline universal across the diverse formats, languages and layouts of herbarium collections, and lightweight to deploy, since no training on large annotated datasets is required. Our Agentic-AI framework goes beyond mere OCR error correction, enabling active reasoning, validation against reference sources, and information extension using available tools to address the concept of the extended specimen. Finally, its architecture is modular, allowing seamless substitution of the OCR and LLM components as newer tools emerge, and we develop a benchmarking tool to evaluate workflow parameters against ground truth samples, enabling continuous performance assessment while the pipeline evolves with LLM and other tools improvements.

## Results

### Pipeline Architecture

The pipeline begins with preliminary image manipulations and image metadata extraction. These steps optimize subsequent text extraction and can be customized for technical or institution-specific needs. For example, we designed it to perform color calibration using reference charts to correct for variations in digitization conditions, automated cropping to isolate specimens and exclude ruler regions, and QR code detection. The next steps of the pipeline are fully configurable via a YAML file, enabling users to specify, e.g., OCR providers, LLM models, taxonomy and geocoding API endpoints, quality thresholds, timeout settings, and retry logic, without modifying source code. This configuration-driven approach allows adaptation to diverse institutional requirements and the technical features of herbarium sheets.

The extraction process starts at the OCR stage, extracting text from herbarium specimen images. A modular architecture allows users to select the engine from multiple providers. At the core of the pipeline is an LLM agent implemented with a dedicated framework (https://pydantic.dev/pydantic-ai). This orchestrator receives OCR text and comprehensive system, user and tool prompts that we developed and iteratively refined during this study. It analyses the global context of the text, identifies relevant information, and dynamically decides which validation tools to use based on detected content. This decision-making process is guided by strict priority rules: information that can be directly extracted as normalized data from the OCR text is always preferred over any inference from external services. Built-in deduplication caching for all tool calls prevents redundant API requests and ensures efficient processing.

Specialized tools are available to the agent, each with specific usage patterns and critical rules designed to optimize extraction quality; these instructions are embedded in the docstrings of the tool functions, so the model receives them as part of each tool’s definition (see Supplemental file 1). For every scientific name identified in the OCR text, species validation against the GBIF taxonomy backbone is mandatory. Parsing of coordinates from DMS formats is prioritized when raw GPS data are present in the label, supporting multiple notation systems. Geocoding services provide location enrichment through a two-step strategy: extracting administrative hierarchy (country, province, municipality) from locality names, and deriving coordinates when these are missing from the label. Altitude retrieval operates in two modes: direct use of OCR values when present or remote API lookup as a fallback.

Data normalization presented a critical requirement for direct database integration and searchability across the extracted information. The pipeline addresses several standardization challenges to ensure compatibility with relational database schemas and DwC field specifications. Author names require consistent formatting to handle variations in orthography, ordering (surname vs. given names), middle names, and the treatment of specimens with multiple collectors or determinators. Geographical data are converted from textual country names to ISO 3166-1 alpha-2 codes, while GPS coordinates, which can appear in numerous formats across herbarium labels, need parsing and standardization to a consistent decimal degree representation. These normalization steps, implemented through a combination of prompt engineering, built-in scripts and dedicated API tools, are essential to prevent data inconsistency across the pipeline’s outputs and enable direct ingestion in a database. An example of end-to-end extraction from raw OCR to structured and normalized output is illustrated in Figure 2.

**Figure 1:**
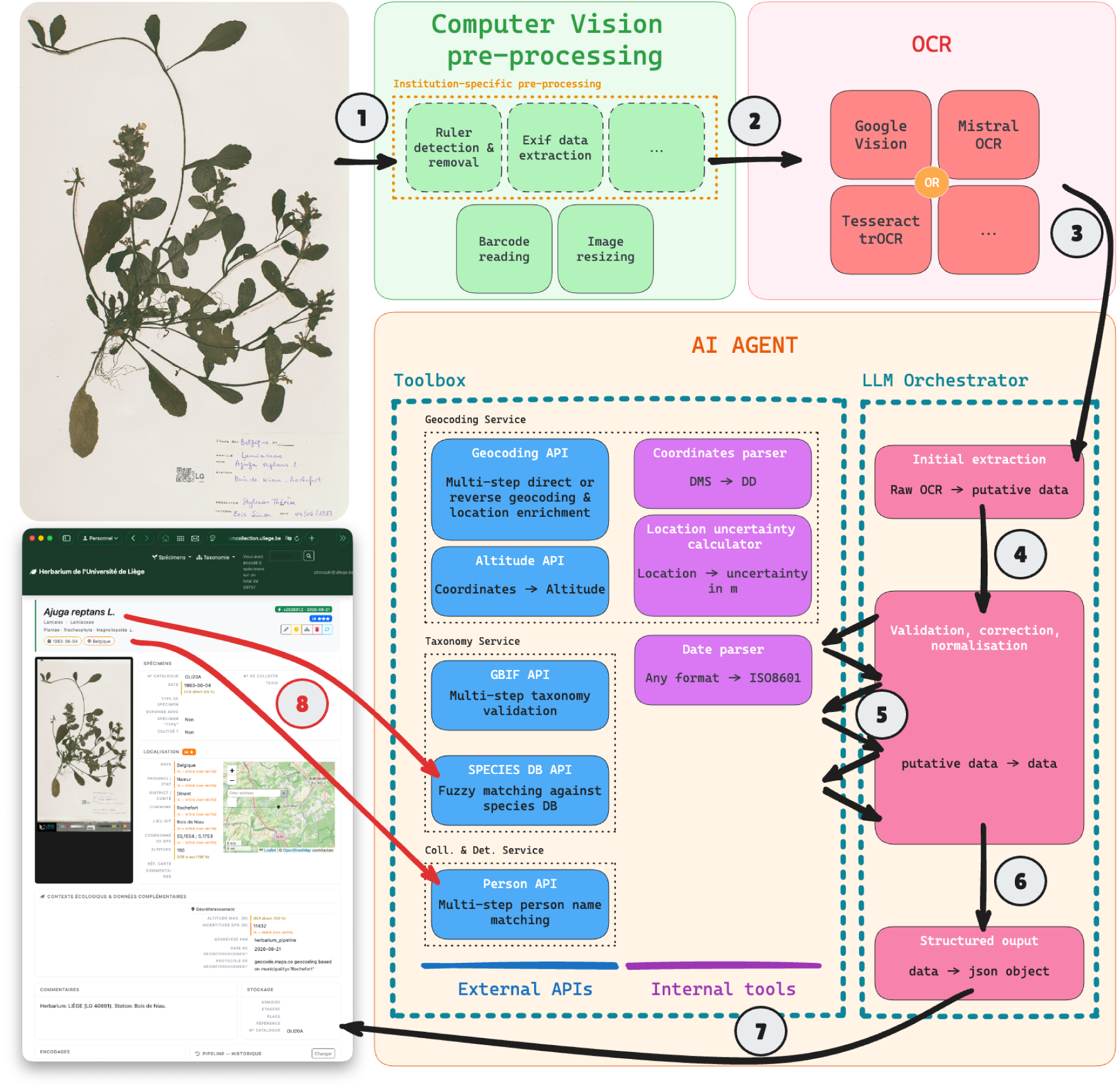
Agentic-AI orchestration pipeline for automated herbarium sheet processing. The workflow comprises eight sequential steps: (1) A digitized herbarium sheet undergoes pre-processing to extract optional metadata (e.g., barcode, EXIF) and prepare the image for OCR (e.g., contrast enhancement, resizing). (2) The full image is submitted to OCR engines (e.g., Google Vision API, Mistral OCR, GLM-OCR) for raw text extraction. (3) The AI Agent receives the unstructured OCR output. (4) Guided by prompt instructions, the Agent interprets the raw text to isolate and extract meaningful information. (5) During this process, the Agent autonomously invokes internal tools (e.g., normalization, validation) and external APIs (e.g., collector and determiner encoding, geocoding, taxonomy) to refine the data. (6) The validated information is then structured into a lightweight and interoperable JavaScript Object Notation (JSON) object for standardized output. (7) The JSON output is directly ingested into a database. (8) After human validation, curated database entries are immediately available as ground truth via dedicated APIs: the Symfony-based web server hosting the database has been augmented with two specialized endpoints that the AI Agent queries to perform fuzzy matching of species or person names. In the figure, black arrows denote the fully automatic agentic pipeline, including the direct ingestion of JSON outputs into the database (step 7), whereas red arrows denote the human-in-the-loop component: curated data are exposed through the species and person APIs only after human review. The herbarium sheet is accessible at https://herbariumcollection.uliege.be/specimen/view/36606.

**Figure 2:**
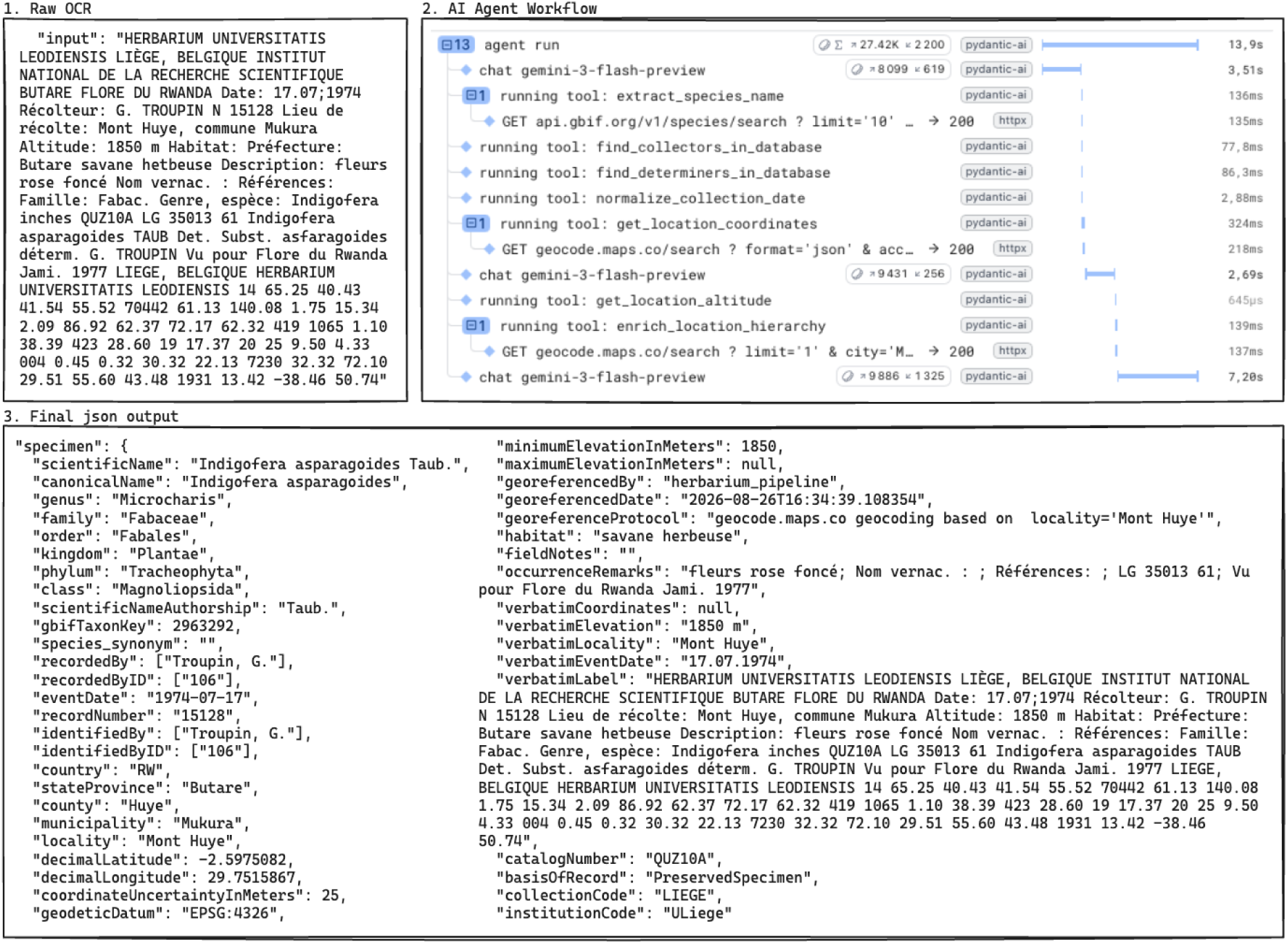
Illustrative end-to-end execution of our pipeline on a single herbarium specimen. (1) Raw OCR of the specimen sheet from Figure 1 yields an unstructured text, combining the printed label, including collector and locality data, rule inscription, and the handwritten determination annotations. (2) Logfire output of the LLM agent orchestrating a sequence of validation and enrichment tools, dynamically invoking species validation against the GBIF taxonomic backbone, collector and determiner resolution from the ULiège Herbarium database, collection-date normalization, and geographic enrichment (coordinate retrieval, geocoding, altitude lookup, and administrative-hierarchy expansion). (3) The final output is a normalized, structured DwC record ready for integration into a relational database.

To evaluate this pipeline’s performance across different reasoning capabilities, we tested 27 LLM models from six major providers (Alibaba, Anthropic, DeepSeek, Google, Mistral AI and OpenAI). This benchmarking utilized our curated ULiège dataset (10 manually transcribed and human-validated herbarium sheets; see Material and Methods) and Google Vision API for OCR, as we established in preliminary assessments that it performs well on herbarium labels of mixed types.

Excepted Gemini 2.5 Flash, all tested models were capable of data extraction. Their performance, evaluated as a mean weighted accuracy, show a large spread from 46.4% to 92.9% (Figure 3). However, the top-10 performing models achieved similar high performance exceeding 82% accuracy, demonstrating the strong capabilities of current state-of-the-art LLMs for this extraction task. Costs of the full processing vary significantly, with the free and locally operated Qwen3.8 costing $1.50 per 1,000 images (the cost of Google Vision API) while Claude Opus 4.8 reaches $260 per 1,000 images—a staggering 173-fold difference. Interestingly, cost does not directly correlate with accuracy. For example, Gemini 3 Flash Preview, priced at $23 per 1,000 images, achieved 92.9% accuracy, outperforming Claude Opus 4.8, which achieved 89.9% accuracy. However, careful examination of the processing log files revealed several models as unsuitable for our specific requirements. GPT-4.1 mini and GPT-4o nano could not produce JSON outputs conforming to our schema, while GPT-5.4-nano and GPT-5.1 failed to consistently invoke tools, resulting in sporadic geocoding attempts despite clear instructions. Finally, Gemini 2.5 Flash struggled with the complexity of our structured data schema (data not shown). These observations underscore that while leading models perform well, architectural limitations in some of them hinder their effective use in agentic pipelines.

**Figure 3:**
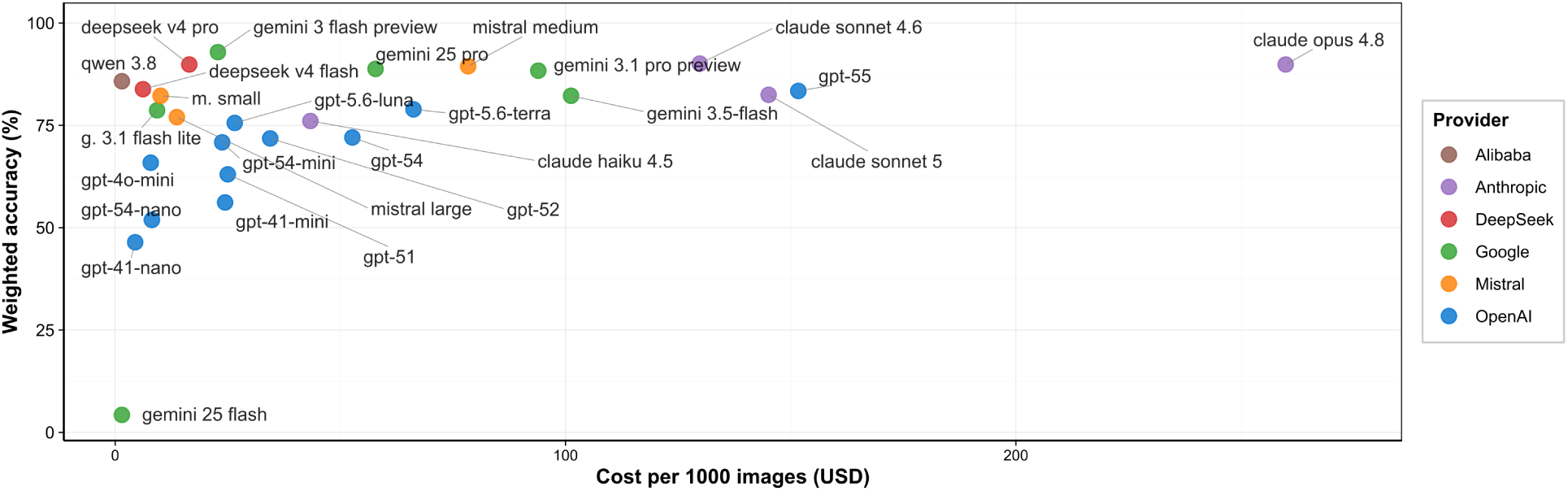
Cost-efficiency relationship across 27 tested LLM models. Mean Weighted accuracy (%)—a mean calculated per model from extraction results on the 10-sheet ULiège development dataset— is plotted against total processing cost per 1000 images (USD), with each model represented as a point colored according to its provider. Models in the upper-left quadrant (e.g., gemini-3-flash-preview at $22.82, 92.89% accuracy) represent the optimal cost-efficiency balance. Models are colored by provider: Alibaba (brown), Anthropic (purple), DeepSeek (red), Google (green), Mistral (orange) and OpenAI (blue). Costs correspond to provider prices as of August 2026; the benchmark was run between 10 and 23 August 2026),

To measure the impact of prompt engineering and tool guidance on extraction quality, we conducted a controlled experiment with the 10 highest-performing models from our initial benchmark. Each model was evaluated across three configurations (Supplementary file 1): (1) an optimized prompt with tool instructions developed through our iterative process, (2) a basic prompt with tool instructions, and (3) a basic prompt without tool instructions. This experimental design allowed us to isolate the individual contributions of prompt sophistication and tool guidance to pipeline performance.

Optimizing the prompts and tool instructions consistently improves extraction quality across all tested models (Figure 4). The most significant gains, measured by mean accuracy across all extractions, were achieved with Mistral medium (24%), Deepseek v4 flash (20%) and GPT5.5 (17%). Tool instructions also enhance performance albeit to a lesser extent for some models like Mistral medium (12%) and GPT5.5 (13%). This demonstrates that explicit guidance on tool usage—concrete instructions about when and how to call each validation or normalization tool, and when not to (see Supplementary file 1)—strengthens the models’ ability to utilize external validation and normalization. However, enriching prompts and tool guidance improves extraction quality but results in an increased computational cost due to higher token usage (from a 0.4 to a 2.75 increase factor).

**Figure 4:**
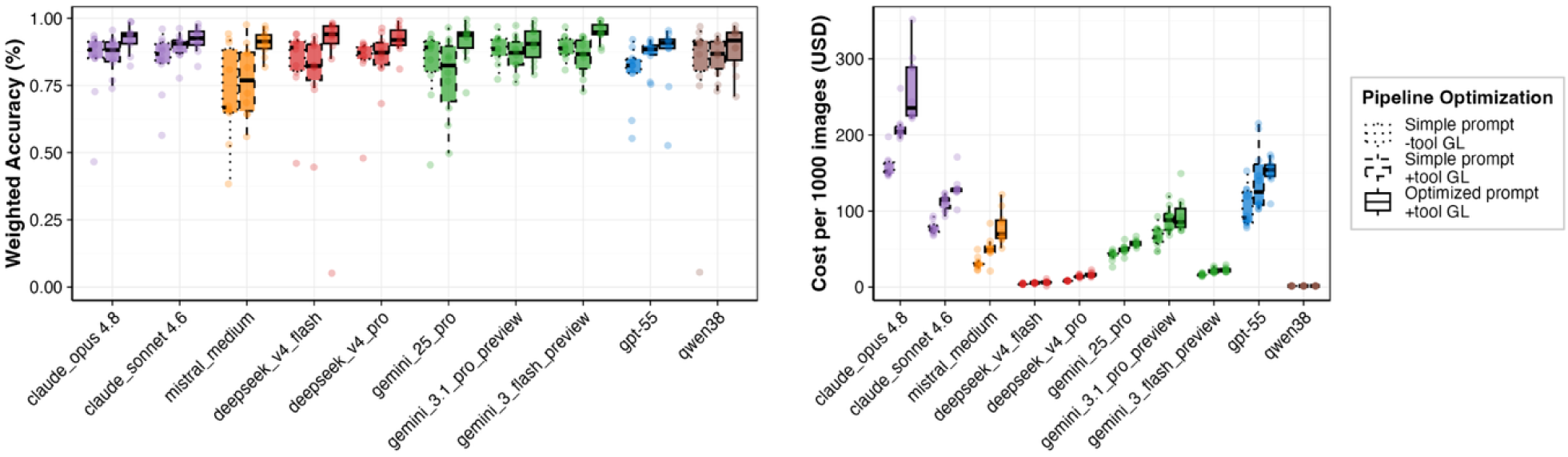
Impact of prompt optimization (system prompt, user prompt and tool instructions) on pipeline performance. Accuracy (left panel) and total processing cost (right panel) were evaluated with 10 LLM models from 6 providers evaluated on the 10-sheet ULiège development dataset. Google Vision API was used for OCR. Models are grouped, ordered and colored by provider, with boxplot border styles indicating pipeline configuration: dotted (simple prompts, without additional tool instructions), dashed (simple prompts with tool instructions), and solid (optimized prompts with tool instructions). Color key: Alibaba (brown), Anthropic (purple), DeepSeek (red), Google (green), Mistral (orange) and OpenAI (blue).

### Optical Character Recognition Evaluation

To create a zero-shot pipeline needing no prior knowledge or training on herbarium sheet layouts or content, we assessed four OCR solutions. Two are paid external APIs: Google Vision API and Mistral OCR 4.1. The other two are open-source and locally operated: a Tesseract/trOCR combination and GLM-OCR served by Ollama. We evaluated the performance of these OCR tools alongside the four most cost-effective models (Figure 3). For comparison, we mocked the OCR step by feeding human-transcribed herbarium sheet annotations directly to the models for processing.

Benchmarking results show that Google Vision API, Mistral OCR and GLM-OCR outputs post-processed by LLMs achieve near-human-level transcription accuracy (Figure 5). Google Vision API slightly outperforms the others across our diverse specimen set. This near-equivalent performance between Google Vision API and our mock OCR validates it as an ideal choice for our zero-shot approach. The Tesseract/trOCR solution, however, shows significant degradation for handwritten specimens with weighted accuracy dropping below 20%. While OCR incurs a modest, fixed cost per image, this expense becomes proportionally significant when paired with the least expensive LLM models. Consequently, its share of total pipeline costs increases mechanically—reaching 36-53% with DeepSeek V4 Flash and 29-36% with Google Vision API—whereas it represents only 7-9% with more expensive but still cost-effective models such as Gemini 3 Flash Preview (Supplementary figure S1).

**Figure 5:**
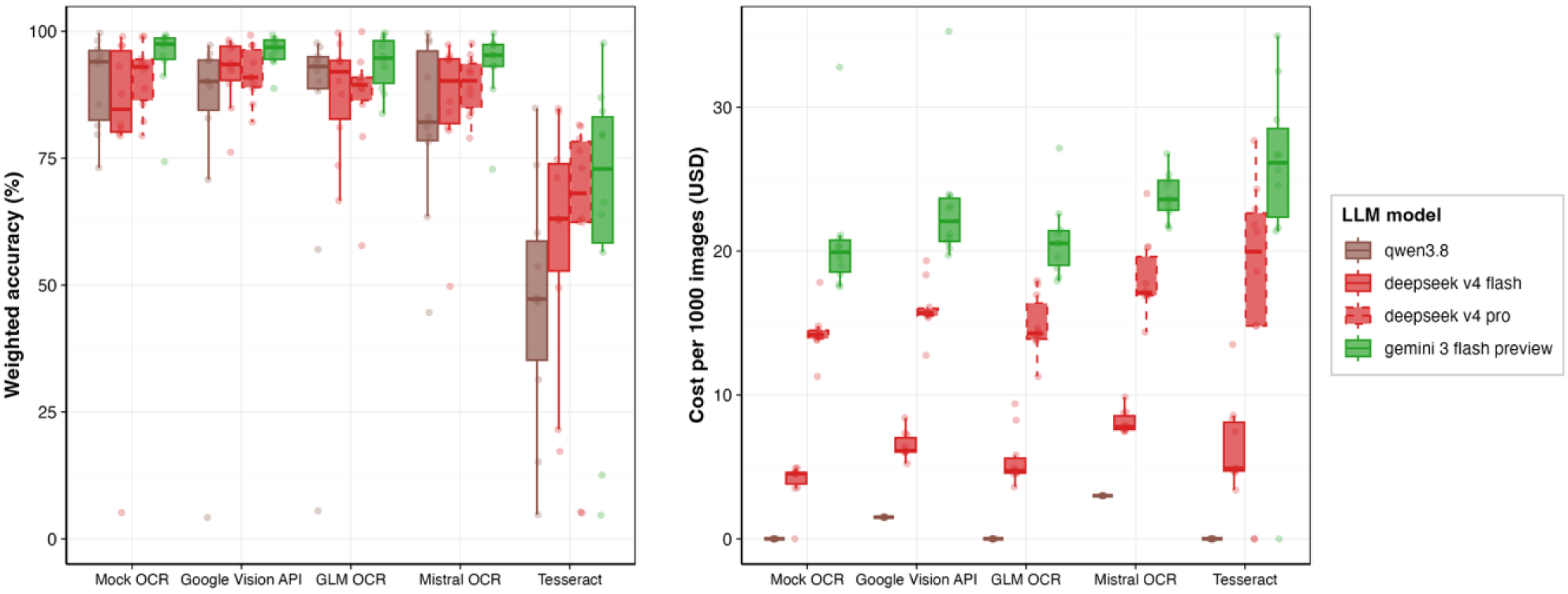
OCR tool performance evaluation for herbarium label information extraction. Weighted accuracy (left panel) and total processing cost per 1,000 images (USD) (right panel) were compared across four OCR tools (Google Vision API, Mistral OCR, GLM-OCR and Tesseract/trOCR) or the human-transcribed annotations (Mock OCR) combined with the four most cost-efficient LLM models (DeepSeek v4 Flash, DeepSeek v4 Pro, Gemini 3 Flash Preview, Qwen3.8) on the 10-sheet ULiège development dataset. For each OCR tool, grouped boxplots display the four LLM models, with individual data points (one per image) overlaid. Models are colored by provider: Alibaba (brown), DeepSeek (red), Google (green). DeepSeek models are distinguished by line type: solid for v4 Flash, dashed for v4 Pro.

### Pipeline Validation on Dillen 2019 Dataset

We validated the pipeline on a 90-specimen subset of the Dillen 2019 dataset^9^ (the sampling of the 90-specimen subset is described in Material and Methods) using the ten highest-performing LLMs of our initial 27-model benchmark (top 10 by weighted accuracy on the ULiège development dataset, spanning six providers and including the open-source Qwen3.8). We obtained an average accuracy of 64%-69% across all models (Figure 6). This is approximately 20% lower than what was scored on our ULiège development dataset, but this apparent performance gap arises from a fundamental difference in ground truth. Indeed, our ULiège dataset employed carefully normalized and human-validated annotations while the Dillen 2019 dataset comprises 1,800 herbarium specimen images from nine collections, with label data transcribed by the contributing institutions under heterogeneous practices; it is thus a benchmark for transcription methods rather than a fully normalized ground truth. We indeed observed that encoding errors and imprecision in non-normalized fields, particularly collector or determiner names, contributed significantly to the overall accuracy loss (cf. Supplementary file 4, table S1). Additionally, we identified geolocation data that, while correctly extracted by our pipeline, differed from the ground truth due to variations in coordinate inference tools, resulting in lower scores despite accurate extraction (cf. Supplementary file 4, table S4).

**Figure 6:**
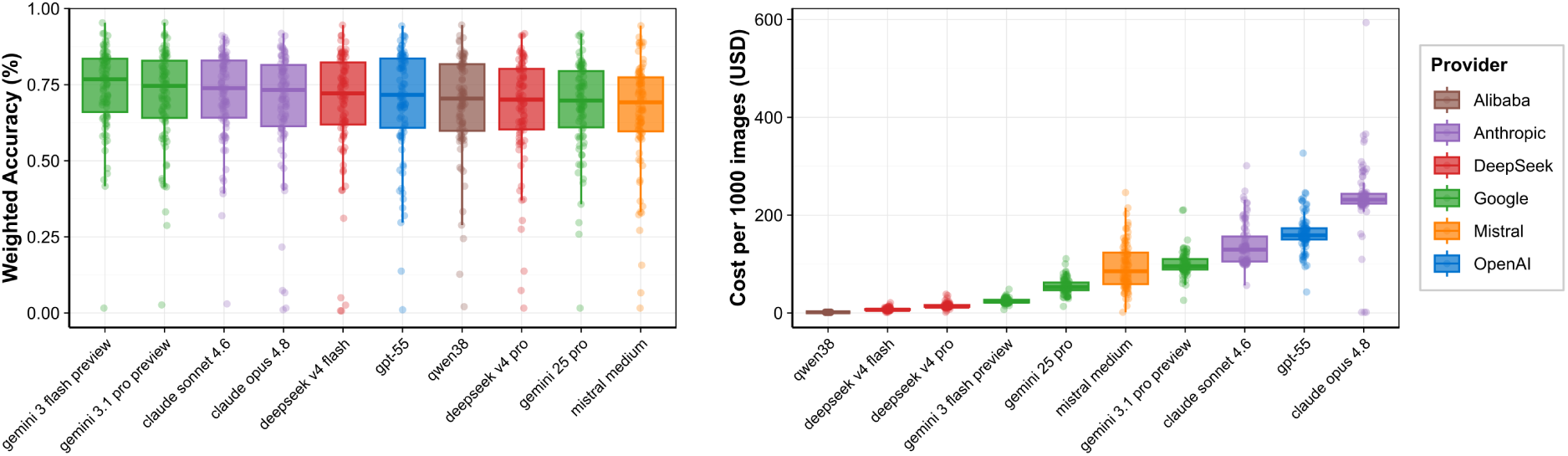
Validation performance of 10 LLM models. Weighted accuracy (left panel) and total processing cost per 1,000 images (USD) (right panel) were evaluated for 10 LLM models from six providers (Alibaba, Anthropic, DeepSeek, Google, Mistral and OpenAI) on the 90-specimen Dillen 2019 validation dataset. Google Vision API was used for OCR. For each metric, grouped boxplots display the models’ performance, with individual data points (one per image) overlaid. Models are ordered from left to right by decreasing median accuracy (left panel) and increasing cost per image (right panel), and colored by provider: Alibaba (brown), Anthropic (purple), DeepSeek (red), Google (green), Mistral (orange) and OpenAI (blue).

Interestingly, the least expensive and fastest models— Gemini 3 Flash Preview and DeepSeek—rivalled or even outperformed more costly alternatives like Claude Opus, Claude Sonnet and GPT 5.5. For example, Claude Opus 4.8 is 35 times and 10 times more expensive than DeepSeek v4 Flash and Gemini 3 Flash Preview, respectively (Figure 6 and Supplementary figure S2).

Field-level analysis revealed variable accuracy across DwC field categories. Taxonomic fields, which naturally benefit from strong normalization standards—even when human transcribed—achieved the highest scores, followed by other intrinsically normalized fields such as country and elevation. This pattern reflects the inherent ambiguity in some field classifications: while scientific names and country codes have well-defined formats, categories such as fieldNotes or occurrenceRemarks contain diverse, unstructured information that is subject to interpretation—either by humans or LLMs—making consistent extraction and validation more challenging (Figure 7). Interestingly, the ’habitat’ field demonstrates that permissiveness does not necessarily correlate with poor performance: although it can take many values and descriptions, and thus resists easy normalization, its semantic meaning is clear both to humans and LLMs, which can extract and classify this type of information from raw text with remarkably good accuracy.

**Figure 7:**
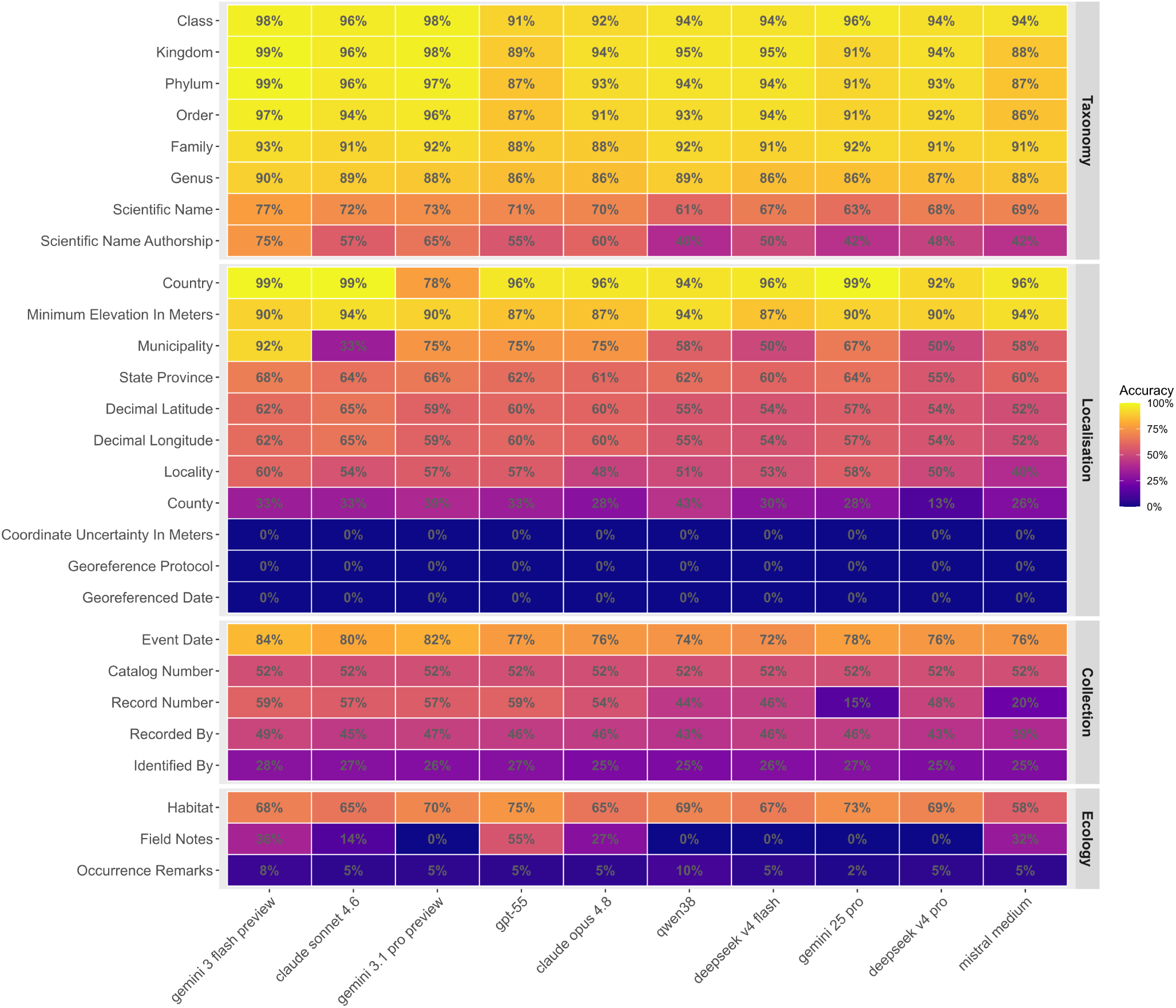
Field-level accuracy evaluation across Darwin Core categories. Weighted accuracy percentages were evaluated for 27 DwC fields with non-empty ground truth in the 90-specimen Dillen 2019 validation dataset (out of the 33 scored fields) organized into four categories (Taxonomy, Location, Collection, Ecology) across 10 LLM models on the 90-specimen Dillen 2019 validation dataset. The heatmap displays accuracy values with color intensity representing performance levels. Fields are ordered within categories from highest to lowest average accuracy (top to bottom), while models are ordered on the x-axis from highest to lowest overall accuracy (left to right).

Our pipeline’s capacity goes beyond direct label data extraction to implement the extended specimen concept. This involves filling up to 43 DwC fields by combining direct observations with inferred data. Evaluating inference quality without pre-normalized ground truth presents a challenge, so we developed an ‘extension recall’ metric based on majority consensus. This metric considers whether a majority of LLM models—previously evaluated as good or excellent on ground truth data—produce a consensus value for a given field. We postulate that a value with a high majority consensus has a reasonable probability of being correct. The metric measures how often a model infers data that achieve consensus. As shown in Figure 8, Anthropic models and Qwen 3.8 most frequently inferred consensus values. DeepSeek v4 Pro, Gemini 2.5 Pro, GPT-5.5 and Mistral Medium performed less well. The remaining models showed similar performance in both extension recall and average accuracy. Since it is difficult to distinguish the best-performing models just by looking at aggregated averages, we calculated these metrics at the image level. Among the less expensive models, Gemini 3 Flash Preview achieved the best overall results by producing the highest number of extractions with both metrics above average (Supplementary figure S3).

**Figure 8:**
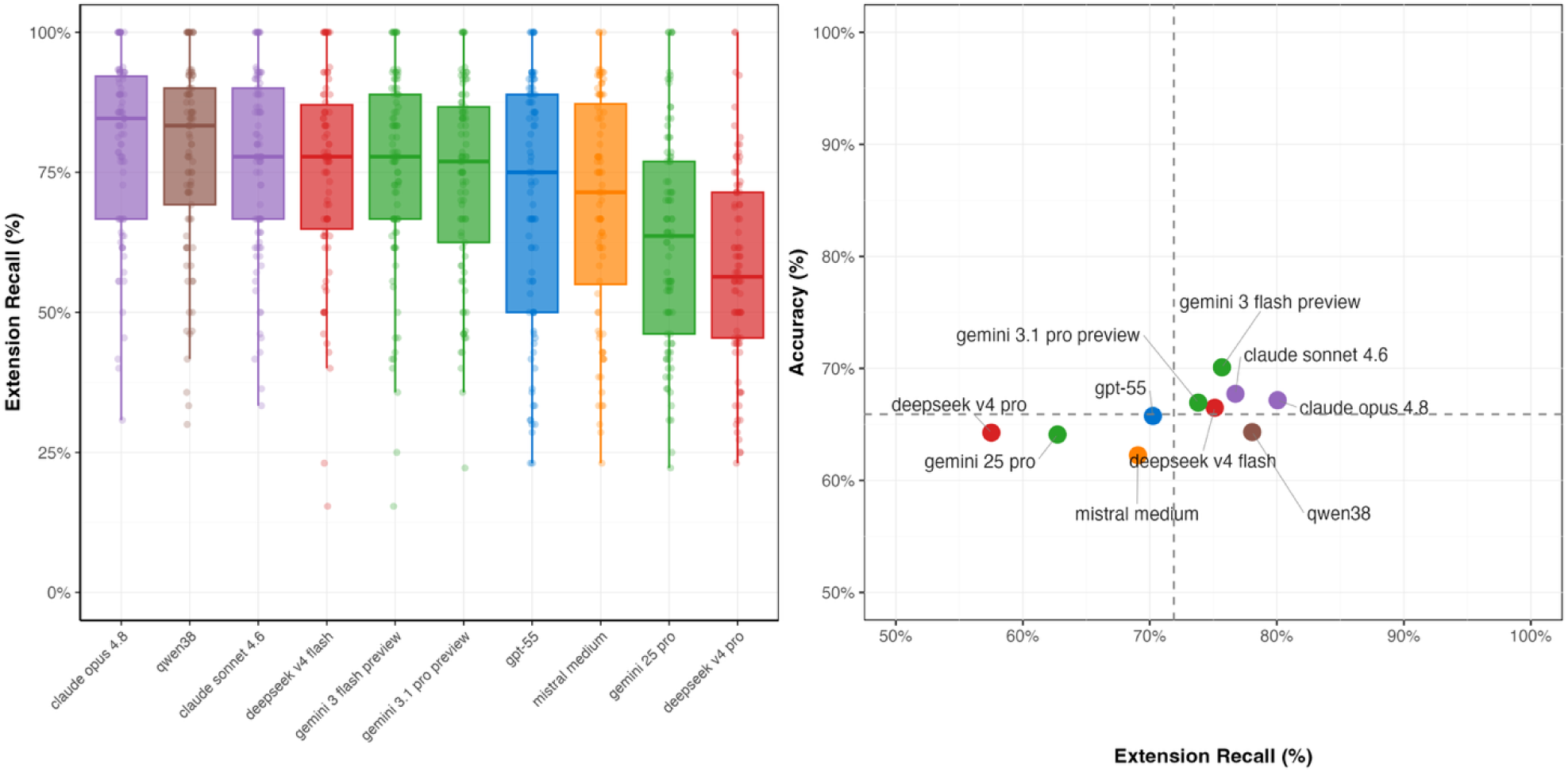
Inferred field extraction performance across LLM models. Extension recall distribution (left panel) and accuracy-recall trade-off (right panel) were evaluated for 10 LLM models on the 90-specimen Dillen 2019 validation dataset. Left panel shows boxplots of extension recall percentages across images for each model, with individual data points overlaid. Right panel positions models by mean extension recall (x-axis, 50-100%) and mean weighted accuracy (y-axis, 50-100%). Models are colored by provider: Alibaba (brown), Anthropic (purple), DeepSeek (red), Google (green), Mistral (orange) and OpenAI (blue). Dashed lines indicate overall mean values. Top-right quadrant indicates optimal performance (High Accuracy + High Recall).

## Discussion

Our pipeline employs a zero-shot, sheet and label layout-agnostic architecture. Unlike previous systems that needed extensive training on domain-specific datasets or were limited in the information they could extract^7,8,30^, our solution was developed and validated using a strategically small yet highly curated dataset of ten specimens from the ULiège herbarium, deliberately selected to encompass the heterogeneity—diverse languages, label layouts, mixed handwritten and printed text, and varied information types—characteristic of real-world herbarium collections and reflected in established benchmarks such as that of Dillen *et al*.^9^. This compact dataset enabled comprehensive testing across 27 LLM models from five major providers while maintaining cost efficiency given the pipeline’s reliance on paid APIs. Critically, this approach confirmed that accurate extraction is achievable without prior training on herbarium label structures, thereby validating our core architectural hypothesis of a universally applicable solution.

Manual data capture (i.e., the transcription and georeferencing of label data from specimen images, excluding the imaging step itself) has long been recognized as a major bottleneck in digitization, accounting for up to 90% of the effort^6,26,31^. Transcription and georeferencing are particularly costly, taking several minutes per specimen manually compared to our average of around 30 seconds (data not shown). Moreover, manual transcription is known to be a difficult task prone to human error and not easily scalable for large collections^32^. While Scott^33^ already suggested that OCR cloud services like Google Vision API could reduce custom development needs, we demonstrated that modern OCR implementations—from cloud services to open-source desktop solutions—have reached a maturity where transcription accuracy ceases to be the primary bottleneck for herbarium label digitization. Consequently, the development paradigm for these systems can shift to prioritize data validation and semantic enrichment rather than raw text extraction. In this context, our pipeline extends previous OCR-LLM approaches^25,26^ by incorporating agentic capabilities necessary for advancing the extended specimen concept^15^. Furthermore, our modular framework ensures adaptability to future AI developments without requiring architectural changes.

Our large-scale benchmarking of 27 LLMs revealed a critical insight for information extraction from herbarium specimens: there is no direct correlation between traditional benchmark performance (often associated with larger size and higher cost LLM) and effectiveness for our specific task. Among the top performers, we found cost-efficient models such as those of DeepSeek and Gemini, and even an open-source model (Qwen3.8), demonstrating that domain-specific suitability does not align with general benchmark leadership. This has substantial practical implications: full digitization of the ULiège Herbarium (∼ 600.000 specimens) would cost up to $156,000 with premium models versus only $13,800 with our optimal configuration, representing over 90% savings while maintaining high accuracy. Our study thus provides public-funded institutions with limited resources a data-driven framework to select cost-effective solutions, addressing the digitization gap challenge^24,34^. To ensure these evaluations remain current as new models emerge, we developed an interactive R/Shiny dashboard available at http://fsc-cloud93.segi.ulg.ac.be/herbai-dashboard that exposes all benchmarking results presented in this paper and enables the integration of new model evaluations. Since the initial benchmarking presented in this manuscript, we have already incorporated results from the latest Google and DeepSeek models into this living benchmark framework, demonstrating the platform’s capacity to evolve alongside AI advancements

To validate our pipeline’s robustness, we tested it on a representative 5% sample of the Dillen 2019 dataset^9^. The selected 90 specimens were evenly distributed across various herbaria and analyzed using a pipeline comprising Google Vision API for OCR and the ten most effective Large Language Models from our initial evaluation. This revealed an average accuracy of 66%-74% across all models, significantly lower than our ULiège development dataset (83%-93%). This performance gap stems from the differences in ground truth preparation as detailed above: our ULiège development dataset was heavily curated and normalized data (e.g., names standardized as “Lastname, abbreviated First Names”) and deliberately enriched with agent-inferred data validated by humans using the same tools, so that the scores obtained on it are not directly comparable to those on raw transcriptions. This curation was nonetheless essential to establish the ground truths needed to evaluate the complex work performed by the AI agent, including inference of data derived from other annotation fields. In contrast, the Dillen 2019 dataset provides raw, largely unnormalized transcriptions from 2000 specimens produced by different teams using varied methodologies and tools, particularly for geolocation—which represents a recurrent source of discrepancy between ground truth and inferred data.

The validity of this ‘tiny ground truth’ approach is supported by the consistency of model rankings across the two datasets: although absolute scores are not directly comparable given their different ground truths (see above), the highest-performing models on the development set also achieve the highest scores on the larger Dillen 2019 dataset. This suggests fine-tuning AI-based tools is achievable with small high-quality datasets and meticulously curated ground truth rather than potentially error-prone large datasets. This external validation further confirms our pipeline’s effectiveness on unseen data, demonstrating its non-dataset-specific nature and robustness across varying data quality levels. This makes it a suitable solution for multi-institutional deployment. Additionally, the validation underscores the value of our cost-efficient model selection, proving high performance is achievable without premium costs even on specimens from external collections not used during pipeline development, despite their heterogeneity.

Our pipeline extends the specimen concept beyond direct label data extraction. It generates up to 43 DwC fields through a combination of direct observations and inferred data. This addresses a key objective in modern herbarium digitization to transform raw label information into richer, more comprehensive records that meet community standards for biodiversity data sharing^15,18^.

To assess inference quality without pre-normalized ground truth, we developed an ‘extension recall’ metric based on majority consensus. This approach rests on a key assumption: if a majority of previously validated models produce a consensus value for a field, that value has a reasonable probability of being correct. Beyond this premise, the metric also serves a descriptive purpose: consensus patterns reveal which models behave similarly—or conversely, uniquely when facing the same context. Our analysis showed that Anthropic and Qwen3.8 models most frequently matched the consensus, while Gemini 2.5 Pro, GPT-5.5, and Mistral Medium exhibited less consistent agreement patterns. Comparing models across multiple criteria is essential for selection: when integrating both accuracy and extension recall parameters, Gemini 3 Flash Preview emerges as the most consensual and accurate model of all (Supplementary figure S3).

However, this consensus-based approach, while valuable for model selection and pipeline optimization, is not infallible. We observed cases where the majority consensus was incorrect while a minority of models provided the correct answer. To address this limitation, our pipeline systematically records verbatim data and tags inferred values with confidence scores, facilitating human validation and enabling a scalable approach to building comprehensive, high-quality digital herbarium datasets.

A critical component of our pipeline is its capacity to produce fully normalized data conforming to DwC standards, a fundamental requirement for interoperability and data sharing in the biodiversity community^16^. This normalization process addresses several key challenges: standardizing author names to handle variations in orthography, ordering, and multiple collectors or determinators; converting textual country names to ISO 3166-1 alpha-2 codes; and parsing diverse GPS coordinate formats into consistent decimal degrees representation. By combining prompt engineering with dedicated API tools for geocoding and taxonomic validation, our pipeline successfully transforms extracted information into structured, database-ready records that enable consistent queries and prevent data inconsistencies. The practical implications extend far beyond mere data formatting: normalized data can be directly ingested into relational databases and exposed through dedicated web interfaces, such as the one we developed for the ULiège Herbarium, that provide human validators with ergonomic access to the same tools used by the AI agent—geocoding services, species name validation, and coordinate parsing—thus simplifying the human-in-the-loop verification process. More innovatively, we closed this loop by making the human reviewing directly available as new ground truth to the agentic AI extraction pipeline by providing it with access to two dedicated APIs that compare and fuzzy match person or species names against validated database entries. Indeed, within a single herbarium, entire collections often contain specimens from the same species or collected by the same individuals, which gives this fuzzy matching a high confidence score and enables correction of poor-quality OCR outputs. This creates a snowball effect where the pipeline becomes increasingly accurate and robust as more specimens are processed and validated, enabling continuous improvement without requiring model retraining.

With only approximately 33% of the world’s herbarium material currently represented in GBIF^20,21^, and an even lower share actually imaged, our capacity to produce normalized, database-ready records at scale represents a substantial contribution to closing this digitization gap. This approach directly operationalizes the “Publish First” philosophy advocated by Johaadien and Torma^34^, enabling rapid publication of normalized data with the capacity for ongoing correction through this feedback loop, thereby accelerating the digitization process while maintaining high data quality standards.

## Material and Methods

### Software Stack

Python 3.10 serves as the core programming environment for the pipeline. For image processing and computer vision tasks, the pipeline was customized to address the specific requirements of herbarium specimen imaging at the University of Liège. OpenCV (v4.10.0, opencv.org) is utilized for color calibration using reference charts to correct digitization variations specific to our local imaging setup, automated cropping tailored to our specimen and ruler formats, and QR code detection for specimen tracking.

The pipeline implements a modular OCR architecture designed for flexibility. Supported OCR providers include Google Cloud Vision API (https://cloud.google.com/vision), Mistral OCR 4.1 (v4.1, https://mistral.ai/news/ocr-4/), GLM-OCR^35^ served through Ollama (v0.32.15, https://github.com/ollama/ollama), and Tesseract (v0.3.13) coupled with trOCR^36^. These are integrated as interchangeable components, allowing users to select the most appropriate tool for their specific requirements. The architecture supports easy integration of additional providers as needed.

Similarly, LLM integration follows a modular design. The pydantic-ai framework (v2.18.0, https://github.com/pydantic/pydantic-ai) orchestrates LLM-based agents that parse extracted text and structure the data. The pydantic library 2.0.0 handles data validation and settings management. The system currently supports multiple providers including Anthropic, DeepSeek, Google, Mistral AI, OpenAI and Ollama, with the capability to add others. A comprehensive list of tested models with versions and usage dates is provided in Supplementary file 5.

### Development and validation datasets

During the pipeline development, a representative dataset comprising 10 specimens from the University of Liège Herbarium was meticulously manually transcribed to ensure extreme precision. This approach was essential for conducting extensive testing across various Large Language Models (LLMs) and configurations, thereby preventing bias towards any single provider while limiting development costs, particularly given the use of paid OCR and LLM APIs. The 10 representative specimens were selected to ensure diversity in languages, label layouts, mixed handwritten and printed text, and information types, including collection locations, dates, geographical coordinates, and ecological data. Each specimen’s annotations were encoded in a dedicated JSON format (https://www.json.org), containing both the original raw text and the expected extraction as DwC normalized fields. The original raw text served as a ground truth for benchmarking OCR solutions, as described below. Images and JSON files are available at https://gitlab.uliege.be/ptocquin/herbAI.

### Benchmarking

The benchmark evaluation framework quantifies extraction accuracy using three distinct values: a null or empty value for absent ground truth and extracted values, a dedicated ’extra’ flag when the pipeline produces values while ground truth was not provided—such values cannot be similarity-scored and are not counted as errors in the primary accuracy; the flag sets them aside as candidate inferred values, which are evaluated separately by the consensus-based extension recall metric described next—, or a similarity score (0.0-1.0) when both ground truth and extracted values are present. The system employs field-specific comparison strategies across the 33 DwC fields covered by the benchmark scoring (of which 26 have non-empty ground-truth values in the 10-sheet ULiège development set and 27 in the 90-specimen Dillen 2019 validation dataset): exact string matching for identifiers, Gestalt pattern matching (Ratcliff and Metzener, 1988) for taxonomic and geographic names via difflib.SequenceMatcher (https://docs.python.org/3/library/difflib.html), Jaccard similarity^37^ for collector/determiner identifier arrays, Haversine distance-based comparison with linear decay for coordinate fields, and percentage-toleranced numeric matching for altitude and uncertainty values. All methods incorporate systematic normalization (case folding, whitespace removal, accent removal for lists) and support multiple alternatives. Field-level scores aggregate into overall configuration scores using a weighted accuracy formula, with latency and economic metrics complementing the evaluation. Detailed field-by-field comparison algorithms are provided in Supplemental File 2.

To complement the primary field-level scoring system, we implemented an ’extension recall’ metric that operates on the ’extra’-flagged cases: it evaluates models’ ability to produce inferred values absent from the ground truth but consensually extracted by multiple configurations. This metric operates by first identifying fields with empty ground truth where a model extracts a non-empty value across all image/field pairs. Extracted values are then normalized (lowercasing, stripping, removing trailing punctuation) and clustered using Gestalt similarity, with a 0.85 threshold to group semantically equivalent values despite formatting variations. A consensus is established when at least 50% of the models agree on a value, and the ’extension recall score’ for each configuration is computed as the percentage of consensus values it successfully detected.

### Iterative Development Through Logging and Benchmarking Metrics

The pipeline implements a dual-logging approach to track agent behavior and refinement cycles. Python’s standard logging module produces timestamped output, providing detailed execution traces of all pipeline components. Optionally, Logfire — a cloud-based observability platform (https://pydantic.dev/logfire) — instruments the pydantic-ai agent and HTTP client for distributed tracing of LLM tool invocations (e.g., GBIF taxonomy validation, DMS coordinate parsing, geolocation services).

By analyzing logs and benchmarking metrics together—scores identify which fields were most frequently mismatched, while logs reveal why a field failed (e.g., tool execution error, low LLM confidence)—we iteratively refined extraction prompts, adjusted tool call ordering and retry strategies, and tuned service thresholds (e.g., GBIF fuzzy-match acceptance scores, geocoding place-rank filters, collector API confidence minimums) to improve overall extraction quality.

### Agentic pipeline development workflow

Throughout the iterative development process, consensus AI-inferred data were incorporated into the expected extraction fields to support the evaluation of the extended specimen concept and normalization to DwC standards, which encompass 43 fields. Furthermore, information such as country codes and collector identifiers was systematically standardized to facilitate database integration and enhance searchability.

### Data and Code Availability

The code supporting the pipeline and the benchmark tools is publicly available in the main repository at https://gitlab.uliege.be/ptocquin/herbAI under a MIT license. The project structure is organized with a src/ directory containing the main CLI entry point batch processing and API server modules. It also includes the pipeline orchestrator, OCR provider implementations like Google Cloud Vision, Mistral OCR 4.1, GLM-OCR Tesseract/trOCR and block filtering utilities. Further modules cover LLM extraction agents and utility functions for structured logging image manipulation and DMS coordinate handling. Tests and benchmarking tools are also included. Documentation is available in the main repository README.

### Use of Artificial Intelligence

The development of the pipeline code, including its testing, was carried out with AI assistance (GitHub Copilot and Mistral Vibe); all AI-generated code was reviewed, tested, and validated by the authors before integration, and the complete source code is publicly available (see Data and Code Availability). During manuscript preparation, Mistral Vibe was also used to improve the language and clarity of the text; all listed authors have read and approved the submitted version and take full responsibility for the accuracy and integrity of the work.

## Acknowledgements

The authors thank Jérôme Degreef (Jardin Botanique de Meise) for enhancing the efforts of herbarium digitalization in the French Community of Belgium, Patricia Mergen, Niko De Meeter, Marteen Trekels and Jonas Depecker (DiSSCo Flanders) for contributing their expertise in herbarium digitalization. The authors also thank volunteers Marie Blanpain and Michel Arnols for their participation in the digitization of herbarium sheets and for helping to improve the human-in-the-loop process.

## Authors contribution

P.T. conceived the study, designed and implemented the agentic pipeline and its code, and drafted the manuscript. L.G. contributed to the digitization of herbarium sheets, the encoding of ground-truth annotations, and the testing of the database. N.M. reviewed and edited the manuscript. D.B. contributed to the design of the evaluation metrics used in this study and reviewed and edited the manuscript.

## Funding acknowledgements

The ULiège herbarium digitalizing platform and early stages of the digitalization process were made possible thanks to the Walloon Region (grant n° 2110235) and a grant from the government of the French Community of Belgium for the purpose of financing participation in the DiSSCo project.

