## Supplementary figures for "Agentic AI for Historical Data Extraction: A Paradigm Shift in Herbarium Specimen Digitization"

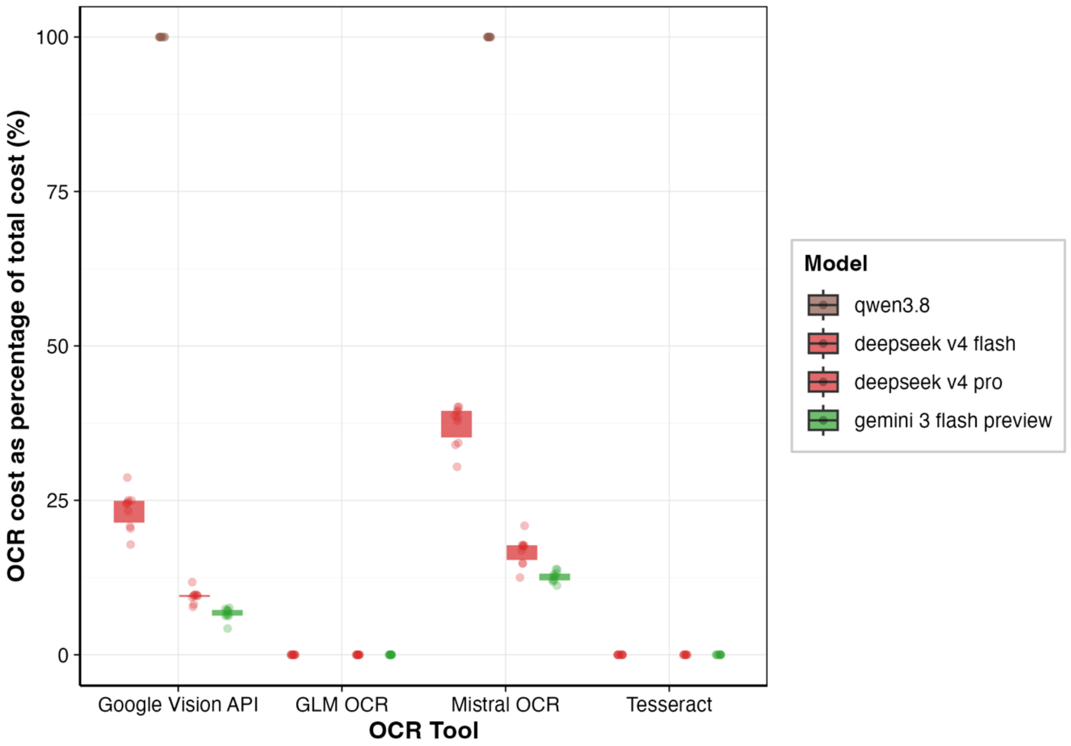


**Supplementary figure S1. OCR share of total pipeline cost**. For each of the four OCR tools tested (Google Vision API, GLM-OCR, Mistral OCR, Tesseract/trOCR), the percentage of total processing cost (OCR + LLM inference) attributable to the OCR step is plotted for the four most cost-efficient LLM models (Qwen3.8, DeepSeek v4 Flash, DeepSeek v4 Pro, Gemini 3 Flash Preview) on the 10-sheet ULiège development dataset. Boxplots show the distribution per OCR tool–model combination, with individual data points (one per image) overlaid. Models are colored by provider (Alibaba brown, DeepSeek red, Google green); the locally served tools (GLM-OCR, Tesseract/trOCR) are free (0%).

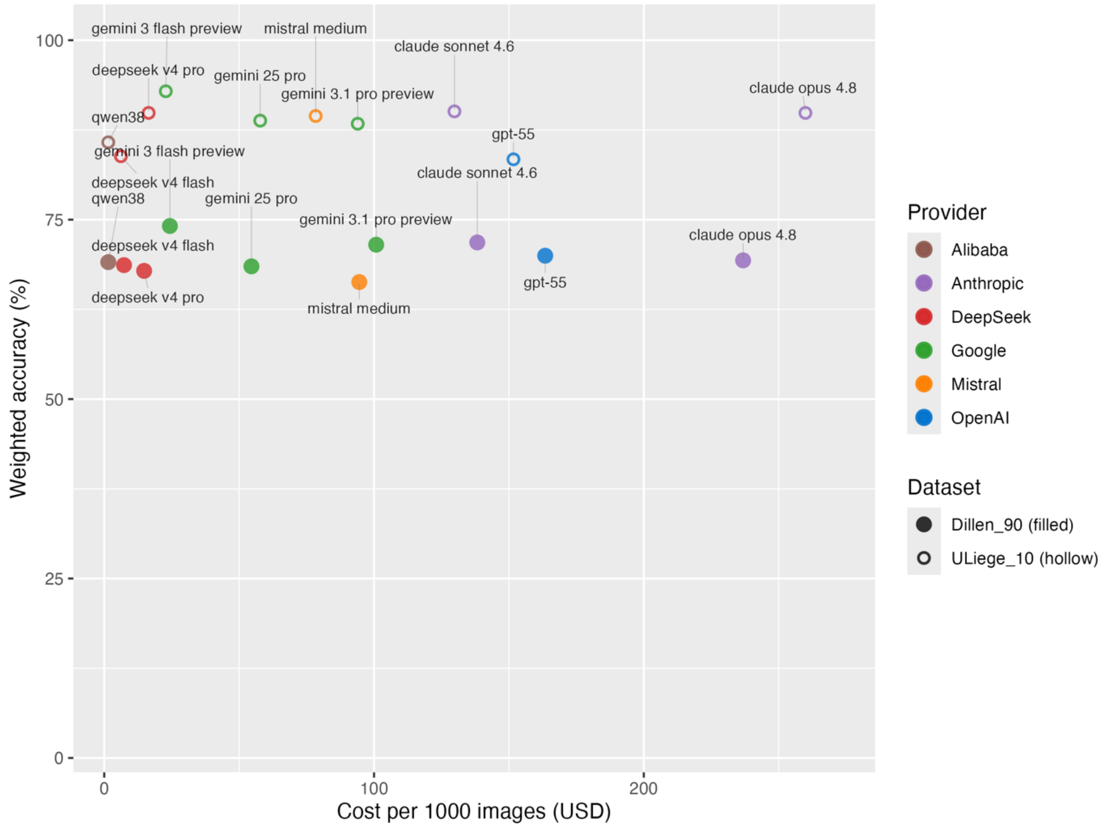


**Supplementary figure S2. Cost-efficiency of the ten models common to both benchmarks, on the 90-specimen Dillen 2019 validation dataset overlaid with the ULiège development dataset (Figure 3)**. Weighted accuracy (%) is plotted against cost per 1,000 images (USD, OCR + LLM); filled points show Dillen 2019 validation dataset performance and hollow points with colored borders show the ULiège results of Figure 3 for the same models. Points are colored by provider (Alibaba brown, Anthropic purple, DeepSeek red, Google green, Mistral orange, OpenAI blue), and points are labeled with model names.

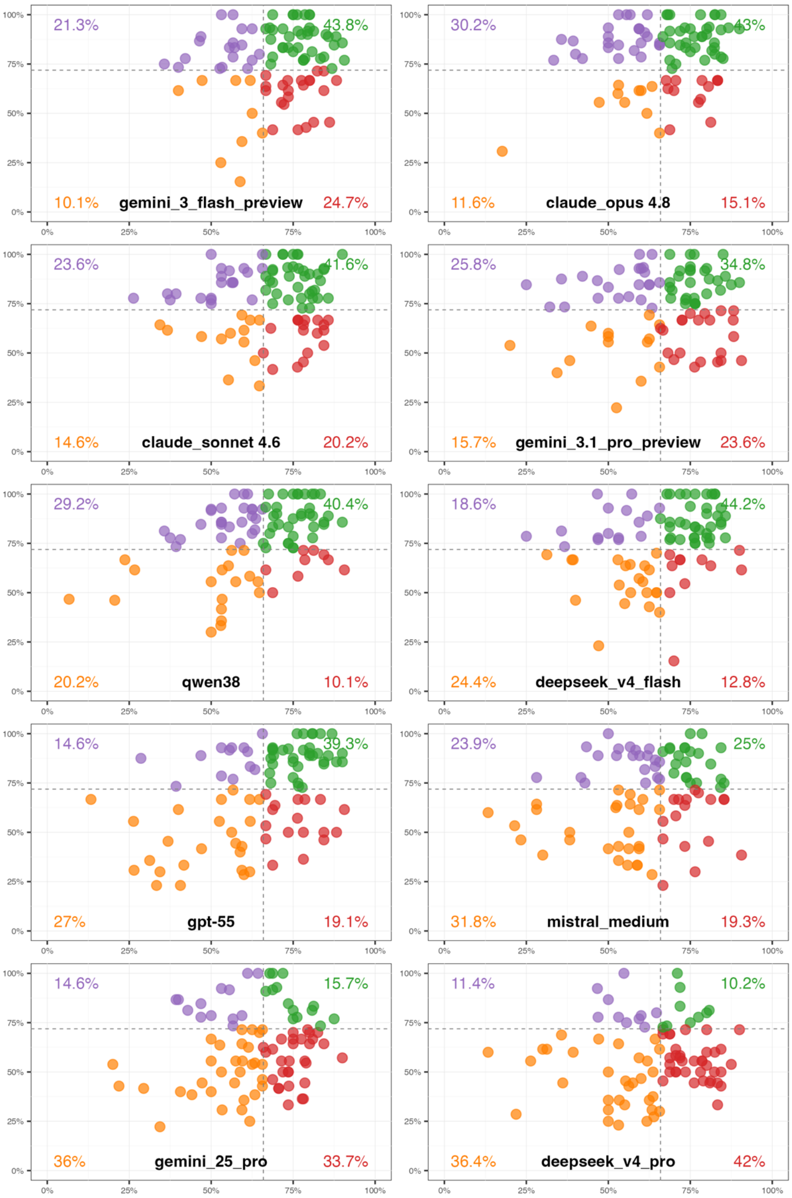


**Supplementary figure S3. Extension recall versus accuracy for each image and model on the 90-specimen Dillen 2019 validation dataset**. A grid of scatter plots (one per model, ordered by provider) shows weighted accuracy (x-axis) against extension recall (y-axis), one point per image; points are colored by quadrant relative to the global mean thresholds (dashed lines), and corner labels give each quadrant's share. Models whose points concentrate in the upper-right quadrant combine high extraction accuracy with inferences that are frequently confirmed by cross-model consensus.
