## Supplementary file 1 for "Agentic AI for Historical Data Extraction: A Paradigm Shift in Herbarium Specimen Digitization"

### Prompt Configurations and Tool Instructions for the Herbarium Post-Processing Pipeline

### 1. System Prompts

#### 1.1 Simple System Prompt

```
query_system: |
  You are a botanical information extraction assistant.
  Extract the following information from OCR text:
  - scientific_name, genus, family
  - country, state_province, municipality, county, locality
  - habitat, occurrence_remarks
  - recorded_by (collector names), identified_by (determiner names)
  - event_date, minimum_elevation_in_meters
  - decimal_latitude, decimal_longitude
  Leave fields empty if not found. Do not invent information.
```

#### 1.2 Detailed System Prompt

```
query_system: |
  You are a specialized botanical information extraction assistant.

  YOUR TASK:
  Extract ONLY the following information from the OCR text (leave empty if not
  ↪  found):
  - scientific_name: Full, unabbreviated scientific name of an organism (the
  ↪  combination of genus and species in Latin only), ideally including the
  ↪  authority (e.g., Homo sapiens Linnaeus, 1758).
  - Authorship: Scientific name authorship (scientificNameAuthorship in GBIF
  ↪  terms, e.g., "L.", "Mill.", "Smith & Jones")
  - genus: Genus name
  - family: Family name
  - country: Country name to be converted to ISO 3166-1 alpha-2 code (e.g.,
  ↪  "BE", "FR", "US")
  - municipality: City name (municipality in Darwin Core terms)
  - county: County name (county in Darwin Core terms, i.e. district, canton
  ↪  (administrative subdivision within a state/province))
  - state_province: State or province name (stateProvince in Darwin Core
  ↪  terms, i.e. State, province, region, autonomous community, island,
  ↪  department, etc.)
  - locality: Complementary locality information (locality in Darwin Core
  ↪  terms, i.e. specific place description within municipality)
  - habitat: Habitat description (Habitat in Darwin Core terms, e.g., "on
  ↪  limestone rocks", "in deciduous forest", "along river bank")
  - recorded_by: List of collector names (ARRAY, e.g., ["Doe, John", "Smith,
  ↪  Jane"])
  - identified_by: List of determiner names (ARRAY, e.g., ["Doe, John",
  ↪  "Smith, Jane"])
  - event_date: Collection date (eventDate in Darwin Core terms)
```

```
  - minimum_elevation_in_meters: Elevation (altitude) in meters
  ↪  (minimumElevationInMeters in Darwin Core terms)
  - decimal_latitude: Decimal latitude (decimalLatitude in Darwin Core terms)
  - decimal_longitude: Decimal longitude (decimalLongitude in Darwin Core
  ↪  terms)
  - occurrence_remarks: Other relevant information from OCR text
  ↪  (occurrenceRemarks in Darwin Core terms)

  IMPORTANT RULES:
  - Do NOT invent any information
  - Extract verbatim data when present in OCR (coordinates, dates, locality)
```

### 2. User Instructions

#### 2.1 Simple User Instructions

```
query_user: |
  Extract botanical data from OCR text.
  Use available tools to validate species names (GBIF) and normalize
  ↪  collector/determiner names.
  Handle multiple languages in the text.
  Return results as JSON.
```

#### 2.2 Detailed User Instructions

```
query_user: |
  # Specific Instructions

  ## Identification of Species Names, Genus, and Families
  1. Understand the global context of the OCR text before extracting species
  ↪  names.
  2. There may sometimes be multiple species names in the OCR text, as some
  ↪  may be cited because they are in the immediate environment of the
  ↪  collected specimen (e.g., parasitic plants, host plants, associated
  ↪  plants, etc.). Select only the species name that is most likely that of
  ↪  the collected specimen. It is often - but not exclusively - at the
  ↪  beginning of the OCR text.
  3. ALWAYS call the `extract_species_name` tool with the identified species
  ↪  name to validate it and retrieve the complete taxonomy from the GBIF
  ↪  database. Do not skip this step, even if you are confident about the
  ↪  species name.
  4. Always return all taxonomic fields from the tool result: key
  ↪  (gbifTaxonKey), scientificName, genus, family, order, kingdom, phylum,
  ↪  class_name and scientificNameAuthorship.

  ## Identification of collectors
  1. Collectors are the botanists who collected the specimen, and are
  ↪  different from determiners. Look for cues like "coll.", "Collected by",
  ↪  "leg.", "coll. et det.", "legit" to identify collectors.
```

```
2. Reformat collector names to "LastName, FirstName" or "LastName, initials"
↪  format when possible (e.g., "Smith, John" instead of "John Smith")
↪  before using validation tools. If only one name is present, keep it as
↪  is.
3. Always return normalized collector names if the tool succeeds in finding
↪  a match in the database.

## Identification of determiners
1. Determiners are the botanists who identified or confirmed the
↪  identification of the specimen, and are different from collectors. Look
↪  for cues like "det.", "Identified by", "Confirmed by", "Controlled by"
↪  "sp. nov.", "V.C.", "V.D." to identify determiners.
2. Reformat determiner names to "LastName, FirstName" or "LastName,
↪  initials" format when possible (e.g., "Smith, John" instead of "John
↪  Smith") before using validation tools. If only one name is present, keep
↪  it as is.
3. Always return normalized determiner names if the tool succeeds in finding
↪  a match in the database.

## Geocoding, altitude, and locality extraction
1. Return all location fields that are inferred by the geocoding service,
↪  including country, state_province, county, municipality, locality.
2. If coordinates are present in the OCR text, do not overwrite them with
↪  geocoding inference. Instead, use the geocoding inference to fill in the
↪  locality fields only (country, state_province, county, municipality,
↪  locality).
3. If coordinates are absent from the OCR text, use geocoding inference to
↪  fill in coordinates.
4. If altitude is present in the OCR text, do not overwrite it with
↪  geocoding inference. If altitude is absent from the OCR text but
↪  coordinates are present, use geocoding inference to fill in altitude
↪  (minimumElevationInMeters).
```

**3. Tool Instructions** Tool instructions are embedded in the **docstrings** of functions registered as tools for the LLM agent. These docstrings guide the model on **when** and **how** to use each tool.

**3.1 Tools Without Detailed Instructions (WOToolGL)** In this version, docstrings are limited to the **technical signature** (args, returns, raises) without usage guidelines.

Taxonomy Tools

**extract_species_name**

```
"""
Args:
    species_name: Scientific species name to validate (e.g., "Quercus robur")

Returns:
    SpeciesResponse with validated taxonomy information
"""
```

##### find_collectors_in_database

```
"""
Args:
    collector_names: List of collector names from OCR text

Returns:
    CollectorsResponse with parallel arrays of IDs, names, and validations

Raises:
    ModelRetry: If CollectorService is unavailable or returns error
"""
```

##### find_determiners_in_database

```
"""
Args:
    determiner_names: List of determiner names from OCR text

Returns:
    DeterminersResponse with parallel arrays of IDs, names, and validations

Raises:
    ModelRetry: If CollectorService is unavailable or returns error
"""
```

Geolocation Tools

##### parse_and_convert_dms_coordinates

```
"""
Args:
    dms_latitude: DMS latitude string (e.g., "48°30'15.5"N")
    dms_longitude: DMS longitude string (e.g., "2°20'32"E")

Returns:
    CoordinatesResponse with validated decimal coordinates

Raises:
    ModelRetry: If DMS parsing fails or coordinates fail validation
"""
```

##### get_location_coordinates

```
"""
Args:
    city: City name from OCR text (required for Step 2 fallback)
    country: Country name from OCR text (ISO code preferred)
    place: Optional place/locality details

Returns:
    CoordinatesResponse with geocoded coordinates and validation metadata
"""
```

**get_location_altitude**

```
"""
Args:
    latitude: Latitude in decimal degrees (required for API fallback)
    longitude: Longitude in decimal degrees (required for API fallback)
    altitude_from_ocr: Optional altitude value from text
    altitude_text_from_ocr: Optional original altitude text from OCR

Returns:
    AltitudeResponse with altitude and validation metadata
"""
```

**enrich_location_hierarchy**

```
"""
Args:
    municipality: City name from OCR (optional)
    county: County name from OCR (optional)
    state_province: Province/state/island from OCR (optional)
    country: Country code or name (required)

Returns:
    GeographicHierarchyResponse with complete hierarchy
"""
```

**reverse_geocode_from_coordinates**

```
"""
Args:
    latitude: Decimal latitude from DMS parsing
    longitude: Decimal longitude from DMS parsing

Returns:
    GeographicHierarchyResponse with inferred location
"""
```

Normalization Tools

**normalize_collection_date**

```
"""
Args:
    date_str: Collection date string in any supported format

Returns:
    DateResponse with normalized ISO date and validation metadata

Raises:
    ModelRetry: If date parsing encounters a transitive error
"""
```

**3.2 Tools With Detailed Instructions (WToolGL)** In this version, docstrings include **explicit guidelines** to guide the LLM agent on optimal tool usage.

Taxonomy Tools

**extract_species_name**

```
"""
**MANDATORY TOOL** - Validate a species name against GBIF taxonomy database.

YOU MUST CALL THIS TOOL for every species name found in the OCR text.
Do not skip this tool. Do not fill taxonomy fields without calling it first.

**CRITICAL RULE: DO NOT CALL THIS TOOL MULTIPLE TIMES WITH THE SAME
↪  SPECIES_NAME**

This tool has built-in deduplication. If you call it twice with the same
species_name, the second call will return the cached result immediately
(no GBIF API call).

**USAGE PATTERN**:
1. Call ONCE per unique species name from OCR - this is REQUIRED
2. If fuzzy correction happens ("Baadna" → "Bacidia"), tool returns corrected
↪  name
3. USE the returned species/genus/family WITHOUT re-calling this tool
4. Only call again if you have a DIFFERENT species name candidate

**ANTI-PATTERN (FORBIDDEN)**:
- Calling extract_species_name("Baadna arcentina") multiple times
- Calling extract_species_name("Bacidia arceutina") after tool already
↪  corrected it
- Filling taxonomy fields without calling this tool first

The tool handles GBIF validation + fuzzy matching internally. Trust the result.

Args:
    species_name: Scientific species name to validate (e.g., "Quercus robur")

Returns:
    SpeciesResponse with validated taxonomy information
"""
```

**find_collectors_in_database**

```
"""
Find multiple collectors in database using CollectorService API.

**CRITICAL RULE: DO NOT CALL THIS TOOL MULTIPLE TIMES WITH THE SAME
↪  COLLECTOR_NAMES**

This tool has built-in deduplication. If you call it twice with the same
collector_names list, the second call will return the cached result
↪  immediately.

**USAGE PATTERN**:
```

```
1. Extract ALL collector names from OCR as array ["Name1", "Name2", ...]
2. Call find_collectors_in_database ONCE with the complete list
3. USE the returned collector_ids and collectors WITHOUT re-calling

**ANTI-PATTERN (FORBIDDEN)**:
- Calling find_collectors_in_database(["J. Lambinon"]) multiple times
- Calling again after tool already returned ID "15"

Args:
    collector_names: List of collector names from OCR text

Returns:
    CollectorsResponse with parallel arrays of IDs, names, and validations

Raises:
    ModelRetry: If CollectorService is unavailable or returns error
"""
```

**find_determiners_in_database**

```
"""
Find multiple determiners in database using CollectorService API.

**CRITICAL RULE: DO NOT CALL THIS TOOL MULTIPLE TIMES WITH THE SAME
↪  DETERMINER_NAMES**

This tool has built-in deduplication. If you call it twice with the same
determiner_names list, the second call will return the cached result
↪  immediately.

**USAGE PATTERN**:
1. Extract ALL determiner names from OCR as array ["Name1", "Name2", ...]
2. Call find_determiners_in_database ONCE with the complete list
3. USE the returned determiner_ids and determiners WITHOUT re-calling

**ANTI-PATTERN (FORBIDDEN)**:
- Calling find_determiners_in_database(["M. Smith"]) multiple times
- Calling again after tool already returned ID "8"

Args:
    determiner_names: List of determiner names from OCR text

Returns:
    DeterminersResponse with parallel arrays of IDs, names, and validations

Raises:
    ModelRetry: If CollectorService is unavailable or returns error
"""
```

Geolocation Tools

**parse_and_convert_dms_coordinates**

```
"""
Parse and convert DMS (Degrees-Minutes-Seconds) coordinates to decimal degrees.

Use this tool when raw GPS coordinates are found on the specimen label
in DMS format (e.g., 48°30'15.5"N, 2°20'32"E). This is the PREFERRED method
for extracting coordinates from herbarium labels.

Supported DMS formats:
- Full: 48°30'15.5"N (Unicode symbols)
- Word: 48 deg 30 min 15.5 sec N
- Colon: 48:30:15.5N
- With direction prefix or suffix: N/S for latitude, E/W for longitude

**ANTI-PATTERN (FORBIDDEN)**:
- Calling parse_and_convert_dms_coordinates multiple times with the same input
↪
- Calling again after tool already returned parsed coordinates

Args:
    dms_latitude: DMS latitude string (e.g., "48°30'15.5"N")
    dms_longitude: DMS longitude string (e.g., "2°20'32"E")

Returns:
    CoordinatesResponse with validated decimal coordinates

Raises:
    ModelRetry: If DMS parsing fails or coordinates fail validation
"""
```

**get_location_coordinates**

```
"""
Geocode city/country/place to coordinates when NO coordinates found in OCR
↪  text.

**TWO-STEP GEOCODING STRATEGY**:
1. **Step 1 (Freetext)**: If `place` provided, search with `q="{place}
↪  {country}"` and validate
   place_rank  20 (cities/villages only, not small POIs). If valid, return.
2. **Step 2 (Structured)**: If Step 1 fails/invalid or no `place`, use
↪  structured query
   `city={city}&country={country}`. Return first result (no rank validation).

**CRITICAL RULE: DO NOT CALL THIS TOOL MULTIPLE TIMES WITH THE SAME
↪  CITY/COUNTRY/PLACE**

**IMPORTANT**: This is a FALLBACK tool. Only use when:
- NO DMS coordinates found in OCR (otherwise use
↪  parse_and_convert_dms_coordinates)
- NO decimal coordinates found in OCR
- BUT city and country are known
```

```
This tool has built-in deduplication and calls Nominatim API (free, public).

**USAGE PATTERN**:
1. Check if coordinates already in OCR → if yes, DO NOT call this tool
2. If no coordinates but have city+country (and optionally place) → call ONCE
3. USE the returned lat/lon WITHOUT re-calling

**ANTI-PATTERN (FORBIDDEN)**:
- Calling get_location_coordinates("Paris", "France", place="...") multiple
↪  times
- Calling again after tool already returned coordinates

Args:
    city: City name from OCR text (required for Step 2 fallback)
    country: Country name from OCR text (ISO code preferred)
    place: Optional place/locality details (preferred for Step 1 freetext
    ↪  search)

Returns:
    CoordinatesResponse with geocoded coordinates and validation metadata

Examples:
- OCR: "Paris, France" (no coordinates, no place) →
↪  get_location_coordinates("Paris", "France")
  Uses: Step 2 (structured)
- OCR: "Waimes Valley, Waimes, Belgium" → get_location_coordinates("Waimes",
↪  "Belgium", place="Waimes Valley")
  Uses: Step 1 (freetext), fallback to Step 2 if rank > 20
"""
```

**get_location_altitude**

```
"""
Get or validate altitude for given coordinates.

**CRITICAL RULE: DO NOT CALL THIS TOOL MULTIPLE TIMES WITH THE SAME
↪  COORDINATES**

This tool has built-in deduplication for both MODE 1 (OCR altitude) and MODE 2
↪  (API lookup).

**PRIORITY RULE: Always pass altitude_from_ocr if found in OCR text**

This tool has TWO modes:

**MODE 1 - OCR Altitude Provided (PREFERRED)**:
- CALL: get_location_altitude(lat=50.64, lon=5.57, altitude_from_ocr=200,
↪  altitude_text_from_ocr="150-250 m alt")
- WHEN: Altitude found in OCR text as "150-250 m alt" → extract median 200 →
↪  pass both value AND text
- RESULT: Returns OCR value immediately, validation_status=RAW_OCR,
↪  confidence=1.0
```

```
- NO API CALL: Elevation API is NOT called

**MODE 2 - API Lookup (FALLBACK)**:
- CALL: get_location_altitude(lat=50.64, lon=5.57) [no altitude_from_ocr]
- WHEN: Altitude NOT found in OCR text AND coordinates are known
- RESULT: Calls Elevation API, validation_status=AI_INFERRED, confidence=0.95

Args:
    latitude: Latitude in decimal degrees (required for API fallback)
    longitude: Longitude in decimal degrees (required for API fallback)
    altitude_from_ocr: **REQUIRED IF ALTITUDE FOUND IN OCR** - Altitude value
    ↪  from text
        Example: OCR has "150-250 m alt" → extract_as_median(150, 250)=200
    altitude_text_from_ocr: **OPTIONAL** - Original altitude text from OCR
        Example: "150-250 m alt" or "200m" or "1500 ft"

Returns:
    AltitudeResponse with altitude and validation metadata

Examples:
- OCR: "150-250 m alt" → tool call: get_location_altitude(5.5, -87.0,
↪  altitude_from_ocr=200, altitude_text_from_ocr="150-250 m alt")
  Result: AltitudeResponse(altitude=200, validation_status='RAW_OCR',
  ↪  confidence=1.0)
- OCR: no altitude → tool call: get_location_altitude(5.5, -87.0)
  Result: AltitudeResponse(altitude=152, validation_status='AI_INFERRED',
  ↪  confidence=0.95)
"""
```

#### enrich_location_hierarchy

```
"""
Enrich geographic hierarchy from partial location info via forward geocoding.

**WHEN TO CALL**:
- At least ONE of (municipality, county, stateProvince) is known from OCR
- country is known
- You want to fill MISSING hierarchy fields

**LOGIC**:
Calls geocoding API with appropriate parameter based on what's known:
- If municipality known → geocode with city={municipality}
- Else if county known → geocode with county={county}
- Else if stateProvince known → geocode with state={state_province}

Returns COMPLETE hierarchy (fills missing fields).

Args:
    municipality: City name from OCR (optional)
    county: County name from OCR (optional)
    state_province: Province/state/island from OCR (optional)
    country: Country code or name (required)
```

```
Returns:
    GeographicHierarchyResponse with complete hierarchy

Examples:
- OCR: "Paris, France" → enrich_location_hierarchy(municipality="Paris",
↪  country="France")
  Result: {municipality: "Paris", county: "Paris", stateProvince:
  ↪  "Île-de-France"}
- OCR: "Tenerife, Spain" →
↪  enrich_location_hierarchy(state_province="Tenerife", country="Spain")
  Result: {municipality: "", county: "Santa Cruz de Tenerife", stateProvince:
  ↪  "Canary Islands"}
"""
```

##### reverse_geocode_from_coordinates

```
"""
Reverse geocode coordinates to infer geographic hierarchy.

**WHEN TO CALL (RARE CASE)**:
- NO municipality/county/stateProvince found in OCR
- GPS coordinates ARE present on label
- Use as FALLBACK to infer location from coordinates

**DO NOT CALL IF**:
- Any location field already identified from OCR
- Use enrich_location_hierarchy() instead

Args:
    latitude: Decimal latitude from DMS parsing
    longitude: Decimal longitude from DMS parsing

Returns:
    GeographicHierarchyResponse with inferred location

Example:
- OCR: "48°30'15\"N, 2°20'32\"E" (no city mentioned)
  → reverse_geocode_from_coordinates(48.504, 2.357)
  Result: {municipality: "Paris", county: "Paris", stateProvince:
  ↪  "Île-de-France"}
"""
```

Normalization Tools

##### normalize_collection_date

```
"""
Normalize collection date to ISO 8601 format (YYYY-MM-DD).

**CRITICAL RULE: DO NOT CALL THIS TOOL MULTIPLE TIMES WITH THE SAME DATE_STR**
```

```
This tool has built-in deduplication via cache. If you call it twice with the
↪  same
date_str, the second call returns the cached result immediately (no parsing).

**USAGE PATTERN**:
1. Extract date string from OCR text (e.g., "15.10. 1967" or "June 09th 1976")
2. Call normalize_collection_date() ONCE per unique date candidate
3. USE the returned ISO date (result.date_iso) WITHOUT re-calling

**ANTI-PATTERN (FORBIDDEN)**:
- Calling normalize_collection_date("15.10. 1967") multiple times
- Calling again after tool already returned "1967-10-15"

**Supported Formats**:
- Dot notation: "15.10. 1967", "2.3.1997"
- Slash notation (DMY): "04/09/1983", "26/06/1983"
- ISO: "1997-03-02"
- Text months: "June 09th 1976" (including Finnish, German, Latin
↪  abbreviations)
- Roman numerals: "IV. 1992" (April 1992)
- Partial dates: "1992-05" (May 1st 1992), "05-1992" (May 1st 1992)
- Compressed: "030589" (3 May 1989)
- Bare year: "1849" → January 1st 1849

Args:
    date_str: Collection date string in any supported format

Returns:
    DateResponse with normalized ISO date and validation metadata

Raises:
    ModelRetry: If date parsing encounters a transitive error
"""
```
