## Supplementary file 2 for "Agentic AI for Historical Data Extraction: A Paradigm Shift in Herbarium Specimen Digitization"

**Scoring Methodology** Scoring methods by field

| Method | Fields | Score Range | Algorithm |
| --- | --- | --- | --- |
| Exact String Match | catalogNumber, gbifTaxonKey, eventDate, georeferencedDate, recordNumber | 0.0 or 1.0 | Case-insensitive exact matching with trailing punctuation normalization; |
| Fuzzy String Match | scientificName, canonicalName, genus, family, order, kingdom, phylum, class, scientificNameAuthorship, species_synonym, country, stateProvince, county, municipality, locality, georeferencedBy, georeferenceProtocol, habitat, fieldNotes, occurrenceRemarks | 0.0-1.0 | Gestalt similarity via difflib.SequenceMatcher (Ratcliff/Obershelp algorithm); lowercase normalization, trailing punctuation stripping |
| Fuzzy List Match | recordedBy, identifiedBy | 0.0-1.0 | Optimal pairing: best match for each expected value against extracted array; average of best scores; lowercase + accent removal normalization |
| Jaccard Similarity | recordedByID, identifiedByID | 0.0-1.0 | Jaccard index (size of intersection divided by size of union) |
| Coordinate Comparison | decimalLatitude, decimalLongitude | 0.0-1.0 | Haversine distance with linear decay: 1.0 if uncertainty, linear decay to 0.5 if 2×uncertainty, 0.0 if $>$ 2×uncertainty; uncertainty auto-calculated from decimal precision |
| Numeric Percentage | coordinateUncertaintyInMeters, minimumElevationInMeters | 0.0 or 1.0 | Binary scoring: 1.0 if values match within ±10% tolerance, 0.0 otherwise |

**Normalization Procedures** All comparison methods apply systematic normalization:

- **Case folding**: Conversion to lowercase
- **Whitespace removal**: Stripping of leading/trailing spaces
- **Trailing punctuation**: Removal via regex [.,:;!?]+$
- **Accent removal**

**Empty Value Handling** Three-case logic for empty ground truth (GT) / extraction (EXT) combinations:

- Both empty: Perfect score
- Only GT empty: match_status = ”EXTRA”
- Only EXT empty: match_status = ”0.0000”
- Both present: Field-specific comparison applies

**Score Aggregation** Field-level scores aggregate into configuration-level scores using weighted accuracy:

- Exact match: 1.0 points
- Fuzzy match: 0.5 points
- Mismatch: 0.0 points

**Weighted accuracy** = mean of weighted scores $\times$ 100 (expressed as percentage)
