## Supplementary file 3 for "Agentic AI for Historical Data Extraction: A Paradigm Shift in Herbarium Specimen Digitization"

### Software Dependencies

#### Core Python Dependencies (Runtime)

| Category | Package | Version Constraint | Purpose | License |
| --- | --- | --- | --- | --- |
| Image Processing | opencv-python-headless | >=4.10.0 | Computer vision operations (color calibration, chart detection, cropping) | MIT |
| Image Processing | pillow | >=11.0.0 | Image manipulation and format conversion | HPND |
| Image Processing | pyexiv2 | >=2.12.0 | EXIF and IPTC metadata extraction from images | BSD-3-Clause |
| Image Processing | pyzbar | >=0.1.9 | QR code and barcode detection | MIT |
| Image Processing | numpy | >=1.24.0 | Numerical computing and array operations | BSD-3-Clause |
| Networking | requests | >=2.32.0 | Synchronous HTTP requests | Apache 2.0 |
| Networking | httpx | >=0.27.0 | Asynchronous HTTP requests with timeout handling | BSD-3-Clause |
| OCR | pytesseract | >=0.3.13 | Python wrapper for Tesseract OCR engine | Apache 2.0 |
| OCR | google-cloud-vision | >=3.9.0 | Google Cloud Vision API client for text extraction | Apache 2.0 |
| OCR | google-generativeai | >=0.8.0 | Google Generative AI (Gemini) client | Apache 2.0 |
| Configuration | pyyaml | >=6.0.0 | YAML configuration file parsing | MIT |
| Configuration | python-dotenv | >=1.0.0 | Environment variable management | BSD-3-Clause |
| File Monitoring | watchdog | >=6.0.0 | Directory monitoring for automated processing | Apache 2.0 |
| AI/ML | openai | >=1.57.0 | OpenAI API client for language models | Apache 2.0 |
| AI/ML | mistralai | >=1.0.0 | Mistral AI API client | Apache 2.0 |
| AI/ML | pydantic | >=2.0.0 | Data validation and settings management using Python type annotations | MIT |
| AI/ML | pydantic-ai[mistral] | >=2.0.0 | LLM-based agent framework with tool calling | MIT |
| Observability | logfire | >=4.15.1 | AI engineering observability platform | Pydantic License |

| Category | Package | Version Constraint | Purpose | License |
|---|---|---|---|---|
| Web Framework | fastapi | >=0.115.0 | Modern, fast web framework for API endpoints | MIT |
| Web Framework | uvicorn | >=0.30.0 | ASGI server for FastAPI | BSD-3-Clause |
| Web Framework | jinja2 | >=3.1.0 | Template engine for HTML generation | BSD-3-Clause |
| Local AI | ollama | >=0.6.2 | Local LLM inference and OCR provider | MIT |

#### AI/ML Dependencies and APIs

| Type | Package/API | Version Constraint | Purpose | Provider |
|---|---|---|---|---|
| OCR | Tesseract OCR | 4.x+ | Open-source OCR engine | HP/Google |
| OCR | Google Cloud Vision | >=3.9.0 | Cloud-based OCR with high accuracy | Google |
| OCR | Mistral OCR | >=1.0.0 | Mistral AI OCR API | Mistral AI |
| OCR | Ollama OCR | >=0.6.2 | Local OCR using LLM models | Ollama |
| LLM | OpenAI Chat API | >=1.57.0 | GPT-4, GPT-4o, GPT-5 models | OpenAI |
| LLM | Mistral AI API | >=1.0.0 | Mistral Large, Medium, Small models | Mistral AI |
| LLM | Google Gemini API | >=0.8.0 | Gemini 2.5, 2.0 models | Google |
| LLM | Anthropic Claude | N/A | Claude Haiku, Sonnet, Opus models | Anthropic |
| LLM | DeepSeek | N/A | DeepSeek Chat model | DeepSeek |
| Agent Framework | pydantic-ai | >=2.0.0 | LLM-based agent orchestration with tool calling | Pydantic |
| Embeddings | Sentence Transformers | >=4.30.0,<4.50.0 | Text embedding models | Hugging Face |

#### External APIs and Web Services

| Service | Endpoint | Purpose | Authentication | Notes |
|---|---|---|---|---|
| GBIF Perfect Match | https://api.gbif.org/v1/species/search | Species taxonomy validation (exact match) | None | Free, no rate limits |

| Service | Endpoint | Purpose | Authentication | Notes |
| --- | --- | --- | --- | --- |
| GBIF Fuzzy Match | https://api.gbif.org/v2/species/match | Species name fuzzy matching | None | Free, no rate limits |
| Google Cloud Vision | https://vision.googleapis.com/v1 | Optical Character Recognition | API Key | Paid service |
| geocode.maps.co | https://geocode.maps.co/search | Forward geocoding (address to coordinates) | API Key | Free tier: 500 requests/day |
| Open-Meteo Elevation | https://api.open-meteo.com/v1/elevation | Elevation data from coordinates | None | Free, generous limits |
| Symfony API - Specimens | /api/specimens | Specimen record management | API Key | PostgreSQL + pgvector backend |
| Symfony API - Collectors | /api/collectors/normalize | Collector name normalization | API Key | PostgreSQL + pgvector backend |
| Symfony API - Species | /api/species/normalize | Species name normalization | API Key | PostgreSQL + pgvector backend |
| Symfony API - Images | /serve-private-image | Specimen image serving | API Key | Long timeout for downloads |

#### OCR Providers

| Provider | Package | Version Constraint | Purpose | System Requirements |
| --- | --- | --- | --- | --- |
| Tesseract | pytesseract | >=0.3.13 | Basic OCR engine | Tesseract OCR engine installed |
| Tesseract+TrOCR | pytesseract | >=0.3.10 | Enhanced OCR with Transformer models | Tesseract, PyTorch, CUDA (optional) |
| Tesseract+TrOCR | transformers | >=4.30.0,<4.50.0 | Transformer models for text recognition | PyTorch |
| Tesseract+TrOCR | torch | >=2.0.0,<2.5.0 | Deep learning framework | CUDA (optional) |
| Tesseract+TrOCR | torchvision | >=0.15.0,<0.20.0 | Computer vision models | PyTorch |
| Mistral OCR | mistralai | >=1.0.0 | Mistral AI OCR API | API Key |
| Ollama OCR | ollama | >=0.6.2 | Local OCR using LLM models (GLM-OCR) | Ollama server running |

| **Provider** | **Package** | **Version Constraint** | **Purpose** | **System Requirements** |
| --- | --- | --- | --- | --- |
| Google OCR | google-cloud-vision | >=3.9.0 | Cloud-based OCR | Google Cloud credentials |
