## Supplementary file 4 for "Agentic AI for Historical Data Extraction: A Paradigm Shift in Herbarium Specimen Digitization"

### Exemplary cases where the construction of the Dillen 2019 dataset, not pipeline performance, explains lower accuracy scores

**Purpose and data source** This supplement documents exemplary cases in which the lower accuracy observed on the 90-specimen Dillen 2019 validation dataset (approximately 66-74% weighted accuracy across models vs. 83-93% on the ULiège development dataset) reflects how the Dillen 2019 dataset were assembled—aggregated as published by nine institutions, without cross-collection normalization—rather than a lower effectiveness of the pipeline. It is based on 15,390 scored field extractions, of which 6,571 scored below 1.0. Low-scoring rows were categorized by comparing expected (ground-truth, GT) and computed values, using the pipeline’s own validation flags (`validation_status`, `validation_source`), cross-model consensus (the modal computed value among the 10 models for a given image-field pair), and, for flagship examples, direct visual verification of the specimen label image.

**Provenance of the Dillen 2019 dataset** The label data in the Dillen 2019 dataset were not transcribed or curated by the benchmark’s authors. For seven of the nine institutions they were downloaded as published via the GBIF API; one institution provided Darwin Core exports directly and another provided JSON exports that were mapped to Darwin Core; the authors state that the data “are provided as they are available now and will not be kept up to date” (Dillen et al., 2019). The benchmark was explicitly designed “to provide developers of transcription methods with a means of optimisation”, and its authors note that transcription platforms “vary considerably in their approaches to quality control and completeness of transcription”, and even flag that the 1,170 collector names in the dataset “will not be exact textual matches” (Dillen et al., 2019). Only 15% of the benchmark specimens carry decimal coordinates at all. The lower scores observed on our 90-specimen subset therefore reflect the heterogeneity of as-published institutional data that the benchmark deliberately aggregates for benchmarking transcription methods, not any deficiency in the benchmark’s own assembly.

**Table S7.1 — Field-level mean accuracy: 90-specimen Dillen 2109 validation dataset (Dillen 90) vs. ULiège 10 (all 10 models pooled)**

| Field | Dillen 90 (%) | ULiège 10 (%) | Gap (pts) |
| --- | --- | --- | --- |
| catalogNumber | 52.2 | 100.0 | -47.8 |
| identifiedBy | 44.7 | 86.3 | -41.6 |
| scientificNameAuthorship | 61.1 | 96.6 | -35.5 |
| recordedBy | 62.1 | 96.5 | -34.4 |
| occurrenceRemarks | 22.7 | 49.6 | -27.0 |
| county | 42.5 | 65.9 | -23.4 |
| decimalLatitude / decimalLongitude | 58.2 | 79.6 | -21.4 |
| locality | 68.8 | 89.9 | -21.1 |
| eventDate | 77.4 | 97.0 | -19.6 |
| recordNumber | 46.1 | 65.0 | -18.9 |
| stateProvince | 70.9 | 89.9 | -18.9 |
| habitat | 75.1 | 91.5 | -16.4 |
| scientificName | 80.4 | 93.0 | -12.7 |
| genus | 90.4 | 98.0 | -7.6 |
| order | 92.2 | 98.0 | -5.8 |
| minimumElevationInMeters | 90.3 | 85.0 | +5.3 |
| family | 92.4 | 97.5 | -5.1 |

| Field | Dillen 90 (%) | ULiège 10 (%) | Gap (pts) |
| --- | --- | --- | --- |
| phylum | 93.1 | 98.0 | -4.9 |
| kingdom | 93.8 | 98.0 | -4.2 |
| class | 95.0 | 98.0 | -3.0 |
| country | 95.0 | 97.0 | -2.0 |
| municipality | 74.3 | 75.4 | -1.1 |

The largest gaps concentrate in free-text fields carried in the benchmark as published by each contributing institution (collector/determiner names, identifiers, geographic names, georeferencing metadata), while fields that institutions commonly standardize before publication (taxonomy, country) remain high.

**Table S7.2 — Collector/determiner names** 815 low-score rows for recordedBy and 561 for identifiedBy. 63% of recordedBy and 36% of identifiedBy low-score rows are fuzzy matches >= 0.5, i.e., the same entity in a different form (342 recordedBy rows have a groundtruth (GT) without comma but the pipeline output in “Last, First” order). In 63/90 images (recordedBy) and 41/59 images (identifiedBy), a majority of the 10 models (>= 6) produced the same value that differs from the GT. The pipeline systematically applies the “Last, First” order and standard abbreviations used in the curated ULiège GT, whereas the Dillen GT keeps raw label order and expanded names; the Dillen GT sometimes records an expedition name whereas the label further names the collectors.

| Specimen (image) | Field | Dillen GT (expected) | Pipeline output (model consensus) | Models agreeing (of 10) | Mean score |
| --- | --- | --- | --- | --- | --- |
| E00071177 | recordedBy | Parris, Barbara S. | Parris, B.S. | 8 | 0.67 |
| TU262135 | identifiedBy | Lisanna Schmidt | Schmidt, Lisanna | 9 | 0.51 |
| E00141058 | recordedBy | Sino-British Qinghai Expedition 1997 | Long, D.G. \| Brickell, C. \| McBeath, R.J.D. \| … | 9 | 0.18 |
| E00263609 | recordedBy | Gaoligong Shan Biotic Survey Expedition - … | Li Heng \| Dao Zhiling \| Ji Yunheng \| Gao… | 5 | 0.16 |
| E00570050 | recordedBy | Vallejo-Marin, M. | Vallejo-Marin, M. \| Lye, G. \| Barragán, D. \| … | 8 | 0.68 |
| K000543516 | identifiedBy | Rye, B.L. | Rye, B. L. | 8 | 0.84 |

**Table S7.3 — Taxonomic names** 408 of the 483 low-score scientificName rows (84%) are flagged `AI_VALIDATED_HIGH_CONFIDENCE` via `gbif_exact`: the pipeline’s value is an exact match in the GBIF backbone, while the Dillen GT carries a non-normalized or outdated form. In 30/62 images, the majority of models (>= 6/10) agreed on a GBIF-validated value different from the GT.

| Specimen (image) | Field | Dillen GT (expected) | Pipeline output (model consensus) | Models agreeing (of 10) | Mean score |
|---|---|---|---|---|---|
| TU284246 | scientificName | Brachypodium pinnatum P.Beauv. | Brachypodium pinnatum (L.) P.Beauv. | 10 | 0.92 |
| E00570050 | scientificName | Mimulus peregrinus Vall.-Marín | Mimulus ×peregrinus Vall.-Marín | 9 | 0.96 |
| TU262028 | scientificName | Carex viridula var. viridula | Carex viridula Michx. | 7 | 0.71 |

**Table S7.4 — Geolocation** 720 low-score rows for decimalLatitude/decimalLongitude; 410 carry `geocoded` (AI_INFERRED) and 52 `dms_label` as validation source. Numeric deltas between GT and computed coordinates: 10 format-only, 17 $<$ 10 m, 2 $<$ 110 m, 32 $<$ 1.1 km, 114 $<$ 11 km, 341 $>$ 11 km (many of the large deltas are GT coordinates rounded to 0.1 deg, i.e., ~11 km).

| Specimen (image) | Field | Dillen GT (expected) | Pipeline output (model consensus) | Models agreeing (of 10) | Mean score |
|---|---|---|---|---|---|
| E00570050 | decimalLatitude / decimalLongitude | 55.0 / -4.0 | 55.4237 / -3.7349 | 10 | 0.00 |
| K000013094 | decimalLatitude / decimalLongitude | -9.83 / -39.47 | -9.8414206 / -39.4819878 | 10 | 0.67 |
| E00071177 | stateProvince | Kerman | Kerman Province | 9 | 0.61 |
| E00112411 | stateProvince | Xizang (Tibet) Aut. Reg. | Tibet | 10 | 0.36 |
| E00113189 | county | Nujiang Lisu Aut. Pref. | Fugong County | 8 | 0.33 |
| E00071177 | locality | Between Darband & Kerman. | between Daband and Kerman | 4 | 0.84 |

**Table S7.5 — Identifiers: barcode-sourced catalogNumber and exact-match recordNumber** catalogNumber scores 52.2% on Dillen 90 vs. 100% on ULiège 10. The pipeline populates catalogNumber exclusively from barcode/QR detection, not from the OCR text. Of the 430 low-score rows, 210 are computed-empty cases on 21 images (10 TU sheets with handwritten, barcode-less accession numbers; 8 BM and 3 L sheets with a visible but undecoded barcode/QR). The other 220 rows are non-empty outputs differing from the GT only in form (prefix variant, alternative barcode). recordNumber low-score rows (291) are all scored 0 under exact string matching although they represent the same number with different separators, padding or prefixes. These cases reflect identifier-population conventions (barcode-only catalogNumber, exact-match recordNumber), not missing information.

| Specimen (image) | Field | Dillen GT (expected) | Pipeline output (model consensus) | Models agreeing (of 10) | Score |
| --- | --- | --- | --- | --- | --- |
| TU262028 (10 TU sheets) | catalogNumber | TU262028 | (empty) | 10 | 0.0 |
| BM000500117 (8 BM, 3 L sheets) | catalogNumber | BM000500117 | (empty) | 10 | 0.0 |
| HA.H3301205 | catalogNumber | HA.H3301205 | H3301205 | 10 | 0.0 |
| K000543516 | catalogNumber | K000543516 | PERTH 07978014 (2 barcodes on the sheet) | 10 | 0.0 |
| K000207860 | recordNumber | NGF36515 | NGF 36515 | 9 | 0.0 |
| BM000500117 | recordNumber | 277/80 | 27780 | 9 | 0.0 |
| B 10 0209586 | recordNumber | DÜR 3512 | 3512 | 10 | 0.0 |
| E00570050 | recordNumber | 11-LED-SEED | 11-LED-seed-2-14 | 8 | 0.0 |

**Caveat: genuine pipeline errors also contribute to the gap** This supplement does not claim that the whole ~20-point gap is ground-truth-side. Genuine extraction errors are present and identifiable in the CSV as score 0.0 without any external validation flag: eventDate contributes 203 such rows (day/month swaps, misread years, label date ranges such as “1945-06-08/1945-06-15” against a single GT date); some sheets (e.g., TU272285) yielded empty extractions for many fields across all 10 models; occasional OCR misreads propagate (e.g., “Schicht” for “Schmidt”, TU262031). The point of this supplement is to illustrate by actual examples that a substantial and quantifiable share of the remaining gap is attributable to the non-normalized, heterogeneous ground truth of the Dillen 2019 dataset.
