## Supplementary file 5 for "Agentic AI for Historical Data Extraction: A Paradigm Shift in Herbarium Specimen Digitization"

### Tested LLM models, versions and usage dates

**Purpose and data source** This supplement lists the 27 LLM models evaluated in the benchmark, with their provider, version, the model identifier used in the benchmark configurations, the date(s) on which each model was used, and the dataset(s) concerned.

### Tested models

| Provider | Model | Model ID (as used in benchmark configs) | Usage date(s) | Dataset(s) |
| --- | --- | --- | --- | --- |
| Alibaba | Qwen3.8 | qwen38 | 2026-08-23, 2026-08-27 | Dillen 90 (validation); ULiège 10 (development) |
| Anthropic | Claude Haiku 4.5 | claude_haiku``_``4.5 | 2026-08-12 | ULiège 10 (development) |
| Anthropic | Claude Opus 4.8 | claude_opus``_``4.8 | 2026-08-09, 2026-08-10, 2026-08-11, 2026-08-13 | Dillen 90 (validation); ULiège 10 (development) |
| Anthropic | Claude Sonnet 4.6 | claude_sonnet``_``4.6 | 2026-08-09, 2026-08-10, 2026-08-11, 2026-08-13 | Dillen 90 (validation); ULiège 10 (development) |
| Anthropic | Claude Sonnet 5 | claude_sonnet``_``5 | 2026-08-12 | ULiège 10 (development) |
| DeepSeek | DeepSeek v4 Flash | deepseek_v4_flash | 2026-08-09, 2026-08-10, 2026-08-11, 2026-08-13 | Dillen 90 (validation); ULiège 10 (development) |
| DeepSeek | DeepSeek v4 Pro | deepseek_v4_pro | 2026-08-09, 2026-08-10, 2026-08-11, 2026-08-13 | Dillen 90 (validation); ULiège 10 (development) |
| Google | Gemini 2.5 Flash | gemini_25_flash | 2026-08-12 | ULiège 10 (development) |
| Google | Gemini 2.5 Pro | gemini_25_pro | 2026-08-09, 2026-08-10, 2026-08-11, 2026-08-13 | Dillen 90 (validation); ULiège 10 (development) |
| Google | Gemini 3 Flash Preview | gemini_3_flash_preview | 2026-08-09, 2026-08-10, 2026-08-11, 2026-08-13 | Dillen 90 (validation); ULiège 10 (development) |
| Google | Gemini 3.1 Flash Lite | gemini_3.1_flash_lite | 2026-08-12 | ULiège 10 (development) |
| Google | Gemini 3.1 Pro Preview | gemini_3.1_pro_preview | 2026-08-09, 2026-08-10, 2026-08-11, 2026-08-13 | Dillen 90 (validation); ULiège 10 (development) |

| Provider | Model | Model ID (as used in benchmark configs) | Usage date(s) | Dataset(s) |
| --- | --- | --- | --- | --- |
| Google | Gemini 3.5 Flash | `gemini_3.5-flash` | 2026-08-12 | ULiège 10 (development) |
| Mistral AI | Mistral Large | `mistral_large` | 2026-08-12 | ULiège 10 (development) |
| Mistral AI | Mistral Medium | `mistral_medium` | 2026-08-09, 2026-08-10, 2026-08-11, 2026-08-13 | Dillen 90 (validation); ULiège 10 (development) |
| Mistral AI | Mistral Small | `mistral_small` | 2026-08-12 | ULiège 10 (development) |
| OpenAI | GPT-4.1 mini | `gpt-41-mini` | 2026-08-12 | ULiège 10 (development) |
| OpenAI | GPT-4.1 nano | `gpt-41-nano` | 2026-08-12 | ULiège 10 (development) |
| OpenAI | GPT-4o mini | `gpt-4o-mini` | 2026-08-12 | ULiège 10 (development) |
| OpenAI | GPT-5.1 | `gpt-51` | 2026-08-12 | ULiège 10 (development) |
| OpenAI | GPT-5.2 | `gpt-52` | 2026-08-12 | ULiège 10 (development) |
| OpenAI | GPT-5.4 | `gpt-54` | 2026-08-12 | ULiège 10 (development) |
| OpenAI | GPT-5.4 mini | `gpt-54-mini` | 2026-08-12 | ULiège 10 (development) |
| OpenAI | GPT-5.4 nano | `gpt-54-nano` | 2026-08-12 | ULiège 10 (development) |
| OpenAI | GPT-5.5 | `gpt-55` | 2026-08-09, 2026-08-10, 2026-08-11, 2026-08-13 | Dillen 90 (validation); ULiège 10 (development) |
| OpenAI | GPT-5.6 Luna | `gpt-5.6-luna` | 2026-08-12 | ULiège 10 (development) |
| OpenAI | GPT-5.6 Terra | `gpt-5.6-terra` | 2026-08-12 | ULiège 10 (development) |
